# Structural and stochastic characterization of Boolean network dynamics in a model of Ebola immunity

**DOI:** 10.64898/2026.12.12.773482

**Authors:** Anindya Mondal, Aniket Aman, Ganesh A. Viswanathan, Deepak K. Agrawal

## Abstract

Boolean networks are useful for modeling biological systems when regulatory interactions are known, but detailed kinetic information is unavailable. However, the logical rules alone do not determine how frequently a particular state is reached or how the network evolves. We examined these questions using a newly developed literature-based 64-node Boolean model of Ebola immunity. We identified fixed points and trap spaces, used random asynchronous simulations to examine destinations from a specified initial condition, and estimated finite-time node probabilities using continuous-time stochastic simulations with sampled transition rates. Although the basal model contained two fixed points, only about 1% of asynchronous trajectories reached the clearance-compatible state. In a separate trap-space monitoring analysis, trajectories entered an invariant region without reaching a fixed point. Even under a condition in which all asynchronous trajectories reached the same fixed point, finite-time probabilities varied across rate assignments. Retesting rate sets that failed an initial all-node numerical stability criterion, using a longer simulation and a wider recording interval, increased the cumulative pass fraction from 69% to 92%. These results illustrate how structural and stochastic analyses provide complementary information about Boolean network dynamics.

## 1 Introduction

Boolean networks are widely used to model biological systems when regulatory interactions are known, but detailed kinetic information is unavailable. Each component is represented by a binary variable whose state changes according to a logical rule [1, 2, 3]. These rules determine how a node responds to its regulators, but the dynamics also depend on the initial condition and how and when nodes are updated. Understanding these dynamics becomes increasingly difficult as the number of possible configurations grows exponentially with the number of nodes.

A first step in studying these dynamics is to identify fixed points and trap spaces. A fixed point is a state that remains unchanged under any permitted update. A trap space is a subspace that the network cannot leave once it enters. Some variables may continue to change within a trap space, and it need not correspond to a single attractor [4, 5]. Identifying these invariant states and regions does not tell us how often they are reached from a given initial condition. Random asynchronous simulations address this question by sampling trajectories in which nodes are selected at random for updating [6].

Random asynchronous updating specifies how nodes are selected but not the timing of state changes. Continuous-time stochastic Boolean models account for transition timing by assigning activation and inactivation rates to individual nodes. MaBoSS implements this approach as a continuous-time Markov process and estimates how network state and node probabilities evolve over time [11, 12]. Unit rates provide a convenient default when kinetic information is unavailable, but predictions under a single rate assignment may depend on assumptions about transition timing [12, 13].

Existing approaches address regulatory threshold constraints, attractor reachability, and the structure of attractor landscapes [7, 8, 9, 10]. Sensitivity to transition rates has also been studied [13]. Here, we examine how the outputs of structural, asynchronous, and continuous-time analyses can be interpreted together. Sampling transition rates allows us to explore finite-time behavior under different kinetic assumptions. The interpretation also depends on how long simulations are run and how numerical stability is assessed.

Ebola immunity provides a case study in which many regulatory interactions have been reported, but their kinetics remain incompletely characterized. The immune response involves interconnected signaling pathways, innate and adaptive immunity, inflammation and viral antagonism [14,15,16,17]. Quantitative models have examined infection dynamics, viral replication, vaccine-induced immunity and antiviral efficacy [18, 19, 20, 21]. A literature-based Boolean model complements these approaches by representing regulatory interactions without requiring detailed kinetic measurements. Supplementary Information (SI) Notes S1–S3 describe the evidence used to construct the network.

In this study, we ask which properties of Boolean network dynamics follow from the logical rules and which depend on the assumptions used to simulate the network. We first identify fixed points and trap spaces, then examine the destinations observed under random asynchronous updating, and finally estimate finite-time node probabilities across sampled transition rates (Figure 1). We also examine numerical stability and distinguish the effects of changing the probability cutoffs from those of changing a Boolean rule.

**Figure 1:**
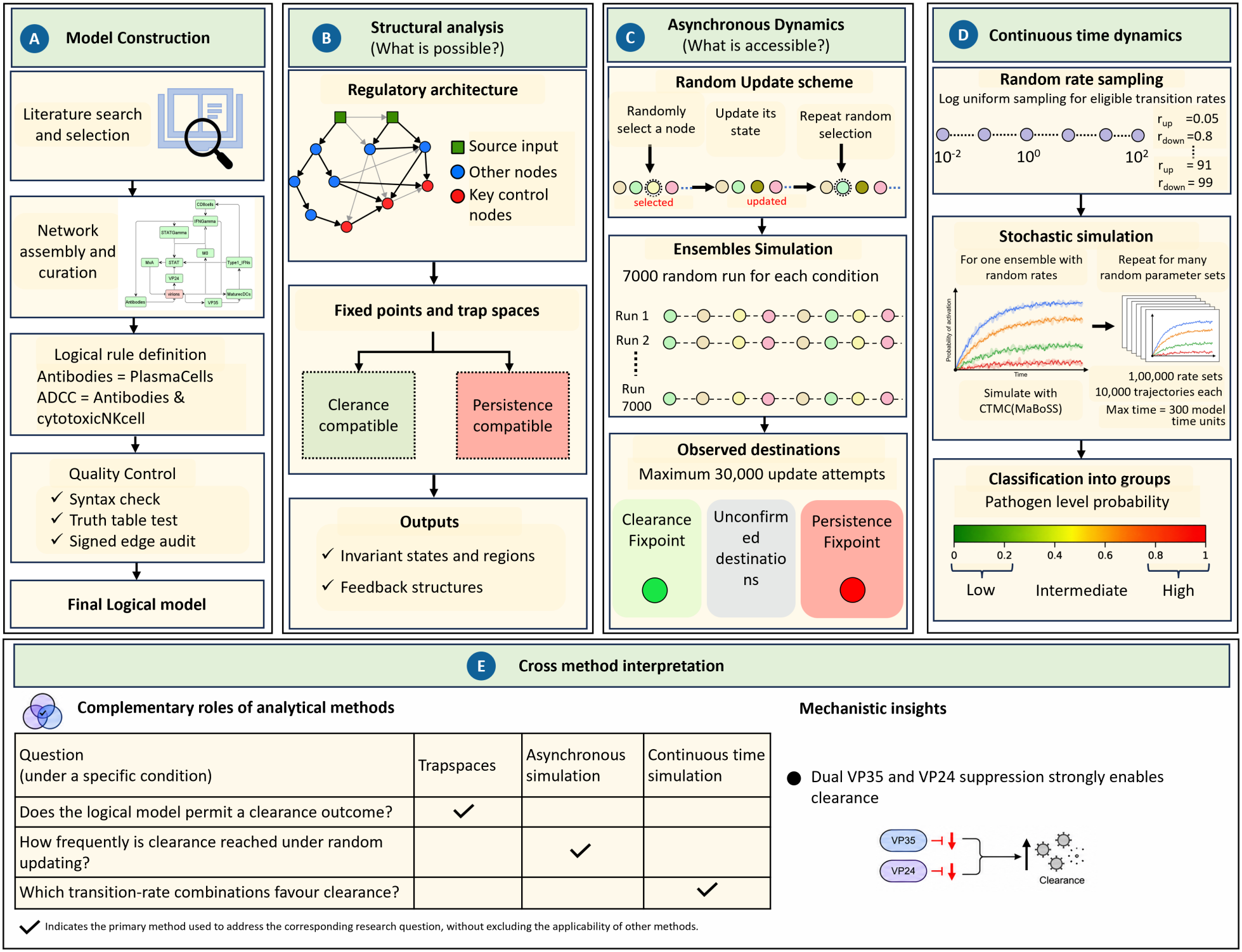
Overview of the computational framework. (A) Boolean network construction from published regulatory interactions and manual checking of the logical rules. (B) Structural analysis of network connectivity, fixed points, and trap spaces. (C) Random asynchronous simulations to examine observed destinations from a specified initial condition. (D) Continuous-time stochastic simulations to estimate finite-time node probabilities across sampled transition rates. (E) Interpretation of the complementary outputs of the three analyses.

## 2 Methods

### 2.1 Biological scope of the network

Ebola virus infection involves disruption of host immune responses and dysregulation of inflammatory processes, which can contribute to tissue injury [14, 16, 17]. We use a literature-based network of these processes as a case study for the computational framework. Figure 2a shows the components and regulatory dependencies of the network, grouped by biological function.

**Figure 2:**
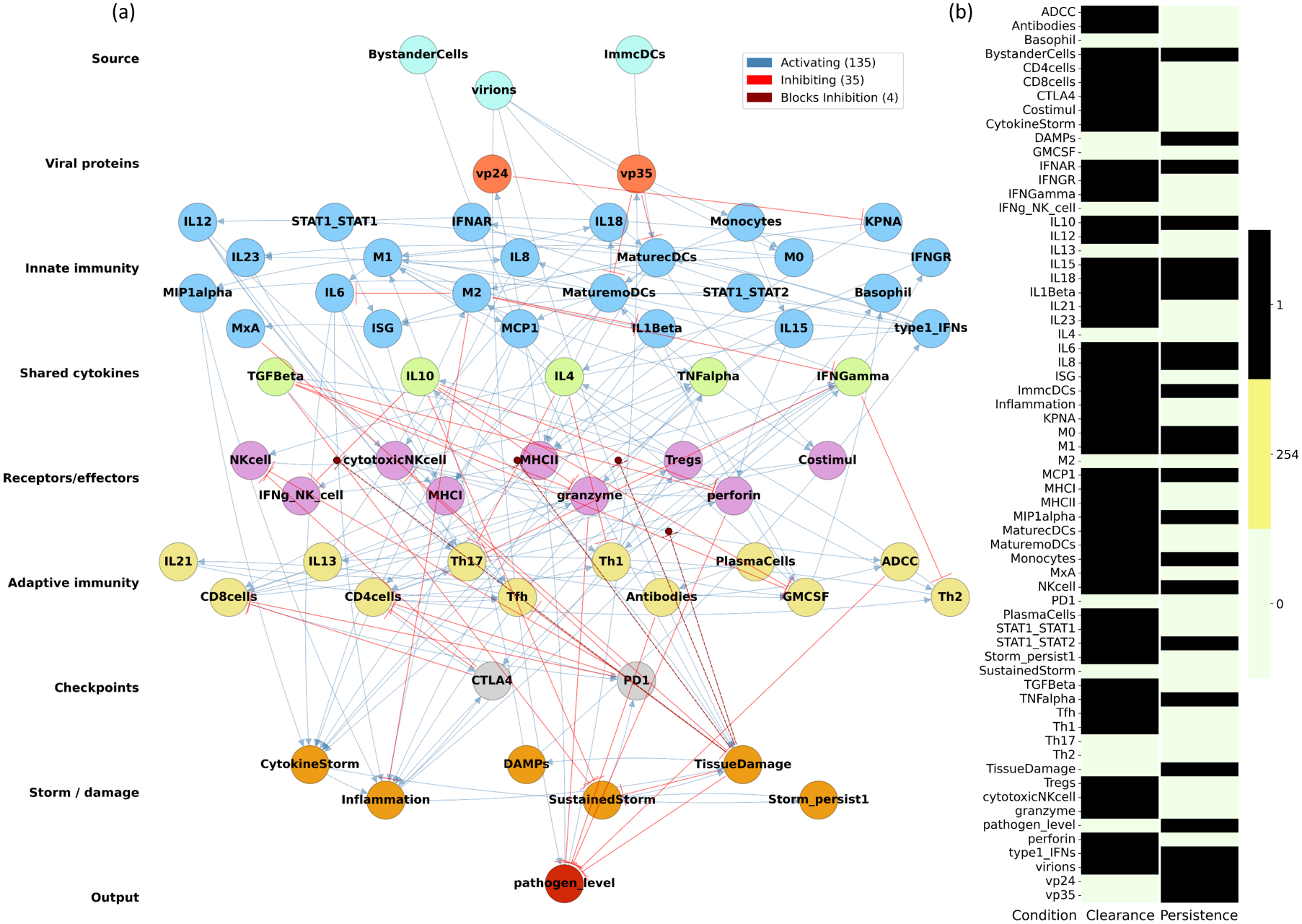
Network structure and basal invariant states. (a) Ebola–host Boolean network arranged by functional group; the legend distinguishes activation, inhibition, and blocking of inhibition as represented by the model dependencies. (b) Basal trap spaces, with black, pale green, and yellow indicating ON, OFF, and unspecified nodes, respectively (254 in the color key denotes an unspecified Boolean variable, not a third value). Trap spaces show states permitted by the rules, not their frequency of occurrence.

The network represents innate and adaptive immune responses, viral proteins, cytokines, and inflammatory processes [14, 15, 16]. It includes immune cells, signaling and antigen-presentation pathways, and immune checkpoints. Inflammation, excessive cytokine responses, and tissue injury are represented as distinct processes (Figure 2a).

The binary pathogen-persistence indicator *Y*_path_ provides a common model output for comparing the computational analyses. ON and OFF denote persistence-compatible and clearance-compatible outcomes, respectively, rather than measured viral load or clinical outcomes. Tissue injury is represented separately and need not follow the pathogen-persistence indicator. The biological meanings of individual variables and their regulatory rules are provided in SI Notes S2–S3.

### 2.2 Boolean model construction and simulation conditions

We selected activating and inhibitory interactions from published human, non-human-primate, and mechanistic studies, prioritizing evidence from Ebola infection. We constructed the interaction map in CellDesigner [22, 23], converted it into an initial SBML-qual model using CaSQ [24], and manually checked the Boolean rules. Evidence that two regulators activate a node does not necessarily establish whether either regulator is sufficient or both are required. The regulatory links and the logical functions that combine them are therefore sources of model uncertainty. The model was not fitted to viral load data, patient outcomes, or experimental time courses. SI Notes S1–S3, Figures S1–S2 and Tables S1–S4 document the literature selection, network construction, node definitions and complete Boolean rules. The network contains 64 variables and 174 unique directed dependencies. Each variable is either ON or OFF; together, their values define the network state. Three source inputs (viral particles, immature conventional dendritic cells and bystander cells) are held ON. Maintaining the viral-particle input in the ON state is a modeling assumption intended to represent continuous viral exposure and to assess the immune system’s ability to control pathogen persistence, as captured by the `pathogen_level` variable. This distinction allows the viral-particle input to remain ON even when the pathogen-persistence indicator is OFF. The remaining 61 variables give |Ω| = 2^61^ *≈*2.305 *×*10^18^ possible Boolean configurations in the basal model. Condition-specific clamps reduce this number.

Table 1 summarizes the model conditions, including interferon activation, conditions involving VP35 and VP24 [25, 26], and selected checkpoint and macrophage states. In each condition, specified nodes were held ON or OFF (clamped) while the other rules remained unchanged. Both simulation approaches used the same initial state before applying these clamps: the three source inputs were ON, and the other variables were OFF. SI Table S5 gives the exact condition definitions. These conditions are changes to the model rather than experimentally tested treatments.

**Table 1.** Different conditions examined in this study. The three fixed source nodes were ON in all conditions. A value of 1 indicates the presence of the represented biological activity, whereas 0 indicates its absence.

| **Condition** | **Persistent clamp** | **Purpose** |
|---|---|---|
| Basal | None beyond the three fixed source inputs | Provides the reference behavior |
| Combined interferon | Type I IFN = ON; IFN-γ = ON | Tests the effect of sustained activation of both interferon signals |
| VP35 removal | VP35 = OFF | Tests removal of the upstream viral inhibitory route |
| VP24 removal | VP24 = OFF | Tests removal of the downstream viral inhibitory route |
| Dual VP removal | VP35 = OFF; VP24 = OFF | Tests simultaneous removal of both viral inhibitory routes |
| Checkpoint perturbations | Selected CTLA4/PD1 combinations | Tests the effects of the current checkpoint rules |
| Macrophage perturbations | Selected M1/M2 combinations | Tests the effects of the current macrophage-state rules |

### 2.3 Structural characterization: fixed points and trap spaces

We first asked which network states or sets of states remain invariant under the logical rules, without assigning transition rates or choosing an update order. After applying the fixed inputs and condition-specific clamps, let *n* denote the number of remaining updateable variables. The network state is **x**(*t*) = (*x*_1_(*t*), …, *x*_*n*_(*t*)), where *x*_*i*_(*t*) *∈* { 0, 1} . Each Boolean rule *F*_*i*_ : {0, 1} ^*n*^ *→ {*0, 1} specifies the next state of node *i* [2].

We represented each rule dependency by a directed edge *j →i* whenever node *j* appeared in the rule for node *i*. We calculated the in-degree and out-degree of each node and identified strongly connected components (SCCs). Within an SCC, each node is reachable from every other node through directed paths. This describes a feedback-connected structure rather than a stable dynamic state. Using bioLQM [27], we computed fixed points and trap spaces for each condition. At a fixed point, every updateable node retains its state:

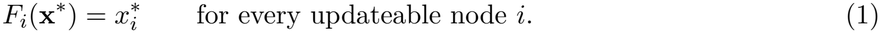

A trap space is more general than a fixed point because it can contain several network states. Some variables are fixed throughout the subspace, whereas others can take either Boolean value. For each node, let *m*_*i*_ *∈ {{*0*}, {*1*}, {*0, 1*}}*. The corresponding subspace is

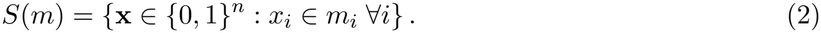

A subspace is a trap space if *F*_*i*_(**x**) *∈ m*_*i*_ for every **x** *∈S*(*m*) and every updateable node *i* [4, 28, 29]. A fixed point or trap space with the output fixed OFF is clearance-compatible. These structural results identify fixed points and invariant subspaces permitted by the logical model but do not establish their reachability from a given initial condition, the trajectories leading to them, or the corresponding reachability probabilities. Furthermore, although every trap space contains at least one attractor, a trap space does not necessarily constitute an attractor itself.

### 2.4 Random asynchronous dynamics

Fixed points and trap spaces do not tell us how often trajectories reach them from a specified initial state. We therefore generated trajectories using random asynchronous updating. At each attempt, one node not subject to a condition-specific clamp was selected uniformly at random [6]. Constant source nodes could be selected, but their values did not change. If an updateable node *i* was selected, its rule was applied while all other nodes retained their states:

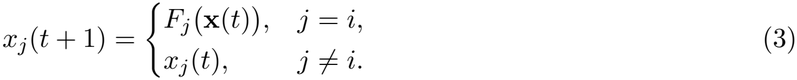

We ran 7,000 trajectories per condition, allowing at most 30,000 update attempts per trajectory. A run stopped when it reached a fixed point, when 1,000 attempts had occurred without visiting a new global state (the recurrence diagnostic), or when it reached the update limit. The last two stopping criteria do not confirm a fixed point or a cycle; we classified these destinations as unconfirmed. For plotting, one dimensionless round represents 64 attempted updates, not one update of each node. SI Note S4 gives the simulation settings, and SI Table S6 reports repeat runs. A separate analysis monitored trap-space membership in the VP24-removal condition using a limit of 100,000 attempted updates (SI Note S8).

For each fixed point, we calculated the fraction of trajectories that reached it before stopping. The denominator was always 7,000, including runs with unconfirmed destinations. These fractions describe observed destination frequencies from the specified initial state under the chosen update scheme, rather than attraction-basin sizes over the full state space. We report two-sided 95% Wilson score confidence intervals for selected fractions. Under the binomial sampling assumption, these intervals quantify trajectory-sampling uncertainty, not uncertainty in the Boolean rules or biological outcomes (SI Note S4).

### 2.5 Continuous-time stochastic dynamics

Random asynchronous simulations do not specify the time between state changes. We used MaBoSS to examine how node probabilities evolve over finite model time for the same Boolean rules [11, 12]. This differs from computing an exact stationary distribution [13]. A Boolean rule specifies whether a node should change state. In the continuous-time model, a permitted switch from OFF to ON occurs at rate 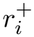, and a permitted switch from ON to OFF at rate 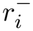. To explore uncertain transition timing, we sampled eligible rates independently:

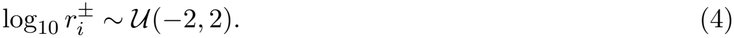

We generated 100,000 rate sets per condition from the log-uniform distribution on [10^*−*2^, 10^2^]. Equal-width intervals on the logarithmic scale have equal probability. This range spans four orders of magnitude and was selected for exploratory analysis rather than inferred from biological measurements. The three source inputs and the pathogen-output node were excluded from sampling; the latter retained unit rates. Rate sets with the same identifier shared sampled values for nodes whose rates were used in both conditions. Parameters for condition-specific clamped nodes were omitted from the applied rate sets. Details of sampling and seeds are given in SI Note S4.

Each rate set specifies one assignment of activation and inactivation rates. For that assignment, we simulated 10,000 stochastic trajectories to estimate the probability that each node was ON over successive recording intervals. The recorded probabilities summarize successive time intervals rather than instantaneous states at interval boundaries. Consequently, the first recorded probability may differ from the specified initial Boolean state. The rates remained fixed within a set, but individual trajectories could differ. Across rate sets, the rates also differed. Both finite trajectory sampling and differences in assigned rates contribute to the variation in estimated probabilities; we did not quantify these contributions separately.

The screening simulations used a maximum model time of 300 and a recording interval of 5. We classified rate sets using the final recorded pathogen-output probability. Separate stability simulations used the same rate-set IDs, with MaBoSS internally generating 10,000 stochastic trajectories for each rate set to estimate all-node probabilities and assess their temporal stability. The asynchronous and MaBoSS time axes are dimensionless and cannot be compared directly or interpreted as clinical time. SI Note S4 describes the simulation and trajectory-selection procedures.

### 2.6 Outcome classification, numerical stability and sensitivity analyses

#### Outcome classification

For a given rate set **r**, the instantaneous probability that node *i* is ON is *p*_*i*_(*t*| **r**) = Pr {*X*_*i*_(*t*) = 1| **r** }. MaBoSS estimates node probabilities over successive recording intervals [11]. We denote the recorded marginal probability by *P*_*i*_(*t*), where *t* indexes the interval. The final recorded pathogen-output probability *p*_path_ was used to assign each rate set to one of three groups:

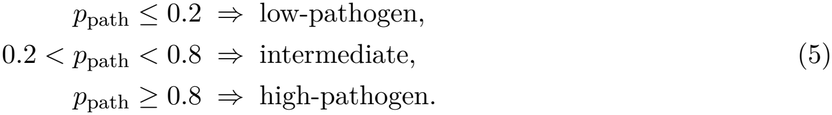

These groups describe finite-time output probabilities, not fixed-point destinations or fractions of individual trajectories.

#### Numerical stability

The output probability may change little even when other node probabilities continue to vary. We therefore compared the recorded probabilities of all nodes between a midpoint and a late interval in a separate, longer simulation. The largest absolute difference across nodes was used as the numerical stability diagnostic:

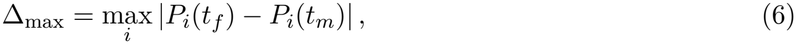

A rate set passed if Δ_max_ *<* 0.01, that is, if every recorded node probability differed by less than 0.01 between the two intervals. The initial protocol used a maximum model time of 5,500 and a recording interval of 100. We compared the intervals indexed by *t*_*m*_ = 2700 and *t*_*f*_ = 5400. In the dual-removal condition, only rate sets failing the initial test were reassessed. The extended protocol used a maximum model time of 50,000 and a recording interval of 400, with *t*_*m*_ = 24800 and *t*_*f*_ = 49600. SI Note S4 provides the full settings. The criterion does not establish stability throughout the intervening period, stationarity of the joint state distribution, or entry into a mathematical attractor. Failure to meet it does not imply pathogen persistence.

#### Sensitivity analysis

We distinguished the effect of changing the classification cutoffs from the effect of changing the logical rule. For the former, we reclassified the existing screening probabilities for the five main conditions using alternative cutoff pairs of 0.1/0.9 and 0.3/0.7 (SI Table S7). Separately, we replaced the OR gate in the interferon-stimulated gene (ISG) rule with an AND gate and repeated structural and asynchronous analyses. The rule definitions and results are given in SI Note S10 and Table S9. The software environment and implementation details are given in SI Note S4; the CoLoMoTo suite supports reproducible logical-model analyses [30].

## 3 Results

Table 2 summarizes the asynchronous and MaBoSS results for the eleven model conditions. The asynchronous columns report the number and percentage of trajectories reaching persistence- or clearance-compatible fixed points. Percentages are calculated using all 7,000 trajectories, including those with unconfirmed destinations. The MaBoSS columns report the number of rate sets in each of the three screening groups, classified according to the final recorded pathogen probability across 100,000 rate sets.

**Table 2:**
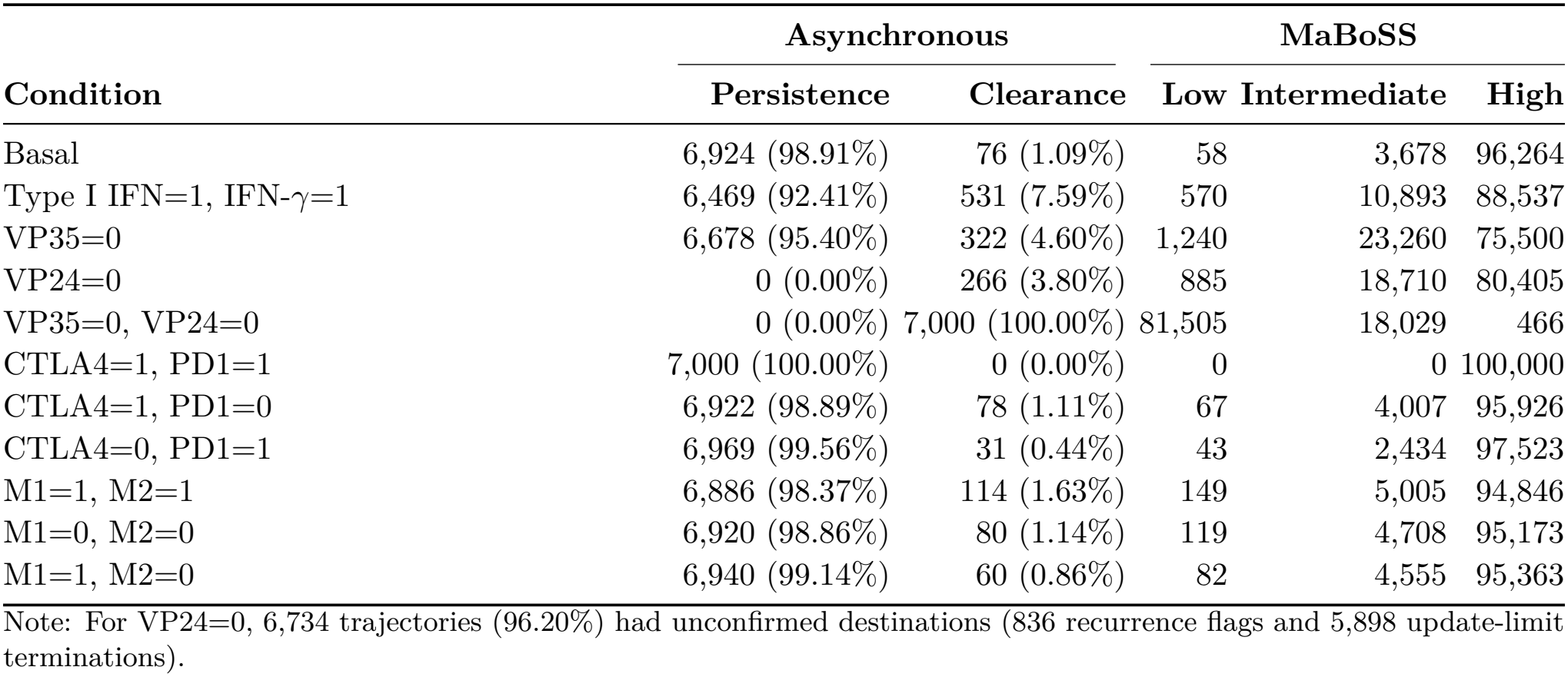
Asynchronous destinations and MaBoSS pathogen-probability groups.

### 3.1 Network structure and invariant states

The network contains 64 variables and 174 directed dependencies (Figure 2a). A single strongly connected component contains 58 of the 61 non-source variables. The remaining six nodes are the three fixed source inputs, monocytes, unpolarized macrophages (M0), and interleukin-15 (IL-15). Detailed degree statistics are given in SI Table S2. The basal logical model permits two fixed points, one persistence-compatible and one clearance-compatible (Figure 2b).

Figures 3a and 4a and SI Figure S10 show the structural states for the other model conditions. SI Note S8 illustrates the distinction between fixed points and non-singleton trap spaces. With the permitted invariant states identified, we next examined how often the fixed points were reached from the specified initial condition.

**Figure 3:**
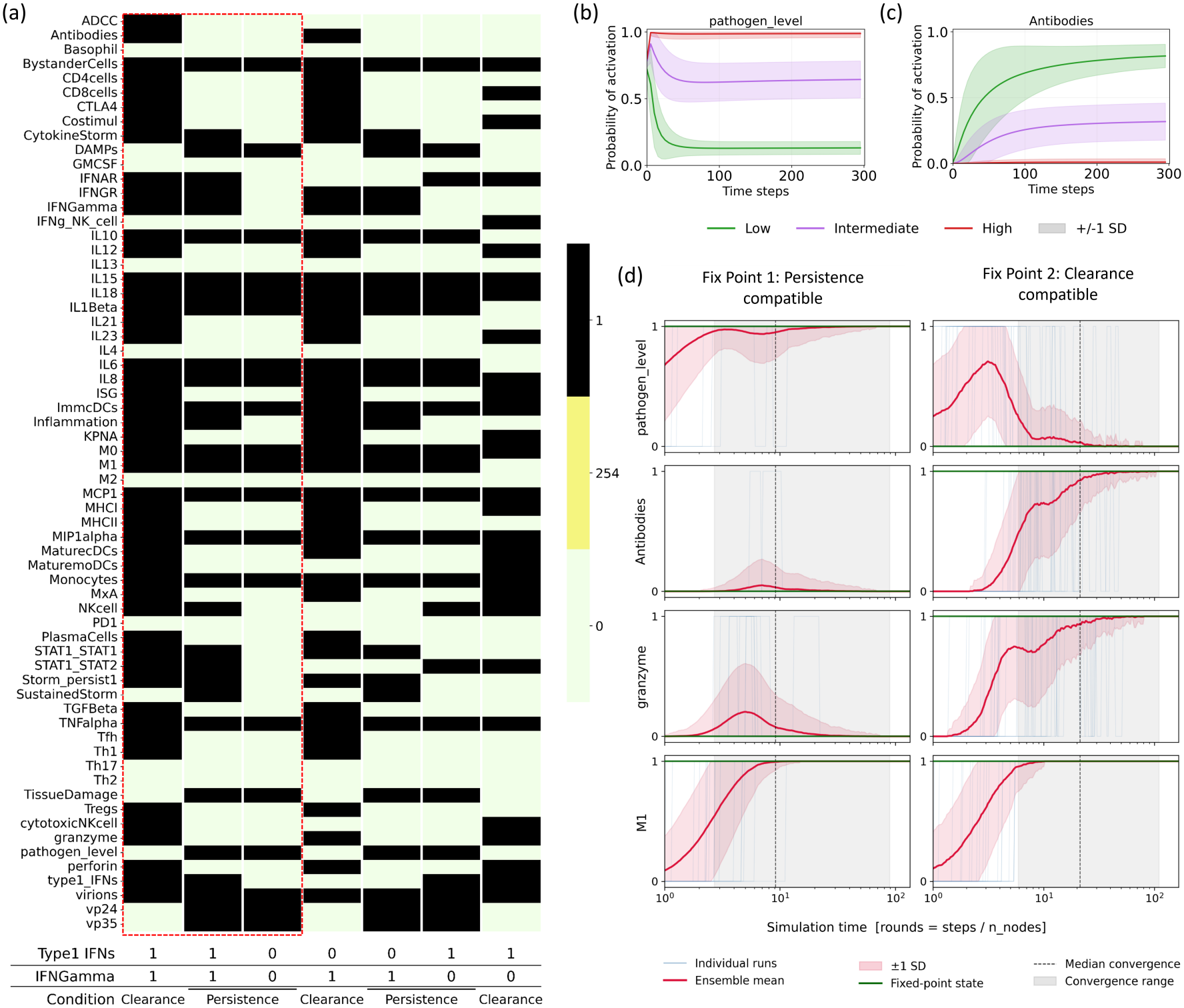
Combined interferon perturbation. (a) Fixed points and trap spaces under the tested Type I IFN and IFN-*γ* combinations; red dashed boxes highlight biologically interpretable model phenotypes. In the structural color key, 254 denotes an unspecified variable. (b,c) Mean recorded probabilities for *Y*_path_ and antibodies, averaged across selected rate sets that passed the initial stability test and grouped by the original screening classification. (d) Representative asynchronous trajectories leading to the illustrated persistence- and clearance-compatible fixed points. Dashed vertical lines indicate median convergence rounds in panel d. One round represents 64 attempted updates. The MaBoSS horizontal axes denote model time, whereas the asynchronous horizontal axis denotes update rounds.

**Figure 4:**
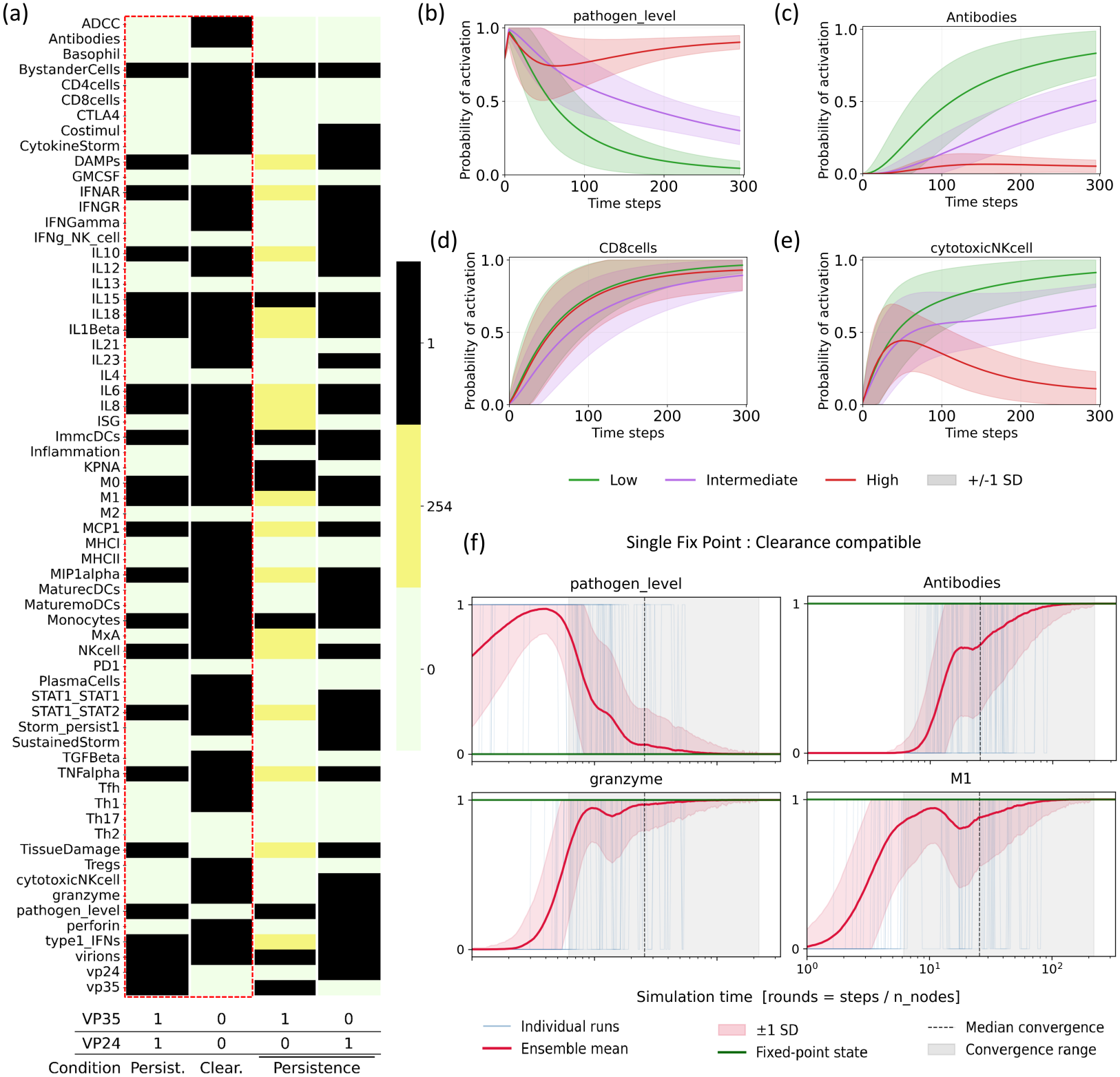
VP35/VP24 perturbation analysis. (a) Fixed points and trap spaces under the tested VP35/VP24 combinations, with red dashed outlines highlighting biologically interpretable model phenotypes. In the structural color key, 254 denotes an unspecified variable. (b–e) Mean recorded probabilities for *Y*_path_, antibodies, CD8 cells, and cytotoxic NK cells, averaged across selected rate sets that passed the initial stability test and grouped by the original screening classification. (f) Representative asynchronous trajectories after dual removal for pathogen output, antibodies, granzyme, and M1; the vertical dashed line marks median convergence. One round represents 64 attempted updates. The MaBoSS horizontal axes denote model time; the asynchronous horizontal axis denotes update rounds.

### 3.2 Observed destinations of asynchronous trajectories

The two fixed points permitted by the basal model were reached with markedly different frequencies. Of 7,000 trajectories, 6,924 reached the persistence-compatible fixed point, and 76 reached the clearance-compatible fixed point (Table 2). The latter frequency was 1.09% (95% Wilson confidence interval: 0.87–1.36%). With combined interferon activation, the corresponding counts were 6,469 and 531, giving a clearance-compatible destination frequency of 7.59% (95% Wilson confidence interval: 6.99–8.23%). Figure 3d illustrates trajectories to the two destinations. Thus, the presence of a permitted fixed point does not imply that it is a frequent destination under the specified initial state and update scheme.

The single- and dual-VP conditions also illustrate why the stopping criteria matter. After VP35 removal, 322 trajectories reached the clearance-compatible fixed point. After VP24 removal, 266 reached this destination, and 6,734 remained unconfirmed. Of the unconfirmed trajectories, 836 triggered the recurrence diagnostic, and 5,898 reached the update limit. In the dual-removal condition, all 7,000 trajectories reached the clearance-compatible fixed point (Table 2; Figure 4f). Neither stopping criterion establishes an eventual destination or confirms a cycle.

In a separate analysis with a maximum of 100,000 update attempts, we monitored trap-space membership (SI Note S8). Of the 7,000 trajectories, 266 reached a fixed point and 6,734 entered and remained in a non-singleton trap space. This illustrates that failure to reach a fixed point need not imply failure to enter an invariant region. The exact attractors within the trap space were not determined.

### 3.3 Finite-time dynamics under uncertain kinetics

In the basal condition, 96,264 rate sets were high-pathogen, 3,678 were intermediate, and 58 were low-pathogen. With combined interferon activation, the corresponding counts were 88,537, 10,893, and 570 (Table 2). These counts describe screening outcomes under the assumed rate distribution, not probabilities of biological outcomes.

In the dual-removal condition, all asynchronous trajectories reached the same fixed point. Yet the estimated finite-time probabilities varied with the sampled rate. Of the 100,000 MaBoSS rate sets, 81,505 were low-pathogen, 18,029 were intermediate, and 466 were high-pathogen. Thus, a consistent asynchronous destination does not establish uniform finite-time behavior across hypothetical rate assignments or the eventual destinations of continuous-time trajectories. Table 2 includes the remaining conditions. SI Note S11 documents the additional checkpoint and macrophage conditions.

Figures 3b–c and 4b–e show how selected node probabilities change over model time. The curves summarize selected rate sets that passed the initial stability test, grouped by their original screening outcome. They do not summarize all sampled rate sets, and similar temporal patterns do not establish causation. SI Notes S4 and S9 describe the selection and plotting procedures; SI Figures S4–S9 show additional examples.

### 3.4 Numerical stability under the initial and extended protocols

The screening groups distinguish between output probabilities at a single observation interval. To assess whether the rest of the network had also changed little between observations, we compared the recorded probabilities for all nodes between two recording intervals. Under the initial protocol, 69,027 of 100,000 rate sets in the dual-removal condition satisfied the criterion. The proportions differed across the original screening groups (Table 3). The remaining 30,973 rate sets were reassessed under the extended protocol. Of these, 23,115 passed the second test. In total, 92,142 rate sets (92.14%) passed at least one test, and 7,858 passed neither (SI Table S8).

**Table 3.** Percentages of rate sets in each original MaBoSS screening group that met the all-node stability criterion between the recording intervals labeled 2,700 and 5,400. Group sizes are given in Table 2.

| **Condition** | **Low-pathogen (%)** | **Intermediate (%)** | **High-pathogen (%)** |
|---|---|---|---|
| Basal | 81.0 | 88.1 | 99.5 |
| Combined IFNs | 85.6 | 89.4 | 98.9 |
| VP35 OFF | 82.0 | 85.9 | 98.5 |
| VP24 OFF | 82.9 | 83.8 | 90.1 |
| VP35 and VP24 OFF | 77.2 | 33.3 | 13.7 |

The 92.14% is a cumulative pass rate, not a pass rate for the extended protocol alone: sets that passed initially were not retested. Because the retest changed both the simulation horizon and the recording interval, the additional passes cannot be attributed to either change in isolation. Neither test establishes stationarity of the joint state distribution.

The original screening labels were retained during stability testing. The differences in pass fractions across screening groups (Table 3) show why the output probability and the all-node stability diagnostic must be interpreted separately. Neither an intermediate screening probability nor failure of the stability test establishes a distinct attractor.

### 3.5 Sensitivity to regulatory logic and classification thresholds

We first examined how the probability cutoffs affect the reported screening groups. Using the same simulated probabilities, we applied cutoff pairs of 0.1/0.9 and 0.3/0.7 to the five main conditions (SI Table S7). The group sizes changed, although the simulated probabilities remained the same. Thus, the reported group sizes depend on the classification cutoffs.

We then examined sensitivity to the logical function itself by replacing the OR gate in the ISG rule with an AND gate, without altering the directed dependency graph (SI Note S10 and Table S9). Under the alternative rule, the overall qualitative outcomes of both fixed-point analysis and asynchronous simulations remained consistent with those of the primary model, although quantitative differences were observed. The major exception was the VP24 removal condition (VP24 = 0), where 6,734 of the 7,000 primary asynchronous trajectories had unconfirmed fixed-point destinations; in the separate trap-space monitoring analysis, 6,734 trajectories entered a non-singleton trap space. In contrast, all 7,000 trajectories reached fixed points under the alternative rule. The broader qualitative contrast between the basal, combined interferon, and dual-removal conditions was preserved, although the observed convergence behavior was sensitive to the choice of logical gate. We did not repeat the MaBoSS screening for the alternative rule.

## 4 Discussion

The three analyses provide complementary descriptions of the same Boolean network. Fixed points and trap spaces identify invariant states and regions, whereas asynchronous simulations show which destinations are observed from a specified initial condition. In the basal model, although two fixed points were permitted by the logical rules, only about one trajectory in a hundred reached the clearance-compatible fixed point. The separate trap-space monitoring analysis also illustrates why failure to reach a fixed point should not be interpreted as failure to enter an invariant region. Recurrence flags and update limits alone do not identify attractors.

Continuous-time simulations provide additional information about timing. Even when all sampled asynchronous trajectories reached the same fixed point, finite-time probabilities varied across rate assignments. The variation reflects both the assigned rates and finite stochastic sampling. The log-uniform distribution was not calibrated to kinetic measurements. We did not systematically compare alternative rate distributions or quantify improvement over a unit-rate model. The screening results are therefore conditional on the specified sampling distribution and simulation procedure.

The numerical stability results illustrate the importance of observation intervals. The cumulative pass fraction increased when initially failing sets were reassessed, but the simulation duration and recording interval changed together. Their individual effects cannot be separated. Agreement between two sets of recorded marginal probabilities does not establish joint stationarity. The sensitivity analyses also distinguish changes to the logical functions from changes to the cutoffs used to classify existing outputs. These tests do not establish robustness to all possible rules, thresholds, or rate distributions.

Several established methods address related computational questions. Trap-space approximations and succession diagrams describe attractor landscapes [5, 9, 10]; Firefront and Avatar estimate attractor reachability [8]; and exact matrix-based approaches characterize stationary behavior in suitable continuous-time models [13]. Our analysis instead reports observed destinations within finite simulation limits and finite-time node probabilities. Reporting unconfirmed destinations, numerical test failures, denominators, rate distributions, and observation settings helps readers interpret these outputs, consistent with recommendations for model curation and simulation reporting [31, 32].

The model construction limits the biological interpretation. The conditions are persistent clamps, not experimentally tested treatments, and viral exposure remains ON. Binary variables simplify continuous biological processes, and evidence from different experimental settings does not independently validate the model dynamics. The output is a qualitative indicator rather than measured viral load. Some reported effects of VP35 on STAT1 and VP24 on STAT3 signaling are not fully represented [33, 34]. The output rule also contains a logically redundant term (SI Table S4), which limits its ability to distinguish the represented immune activities. The findings concern one network, one specified initial state, and hypothetical kinetics; their generality across other networks remains to be assessed.

## 5 Conclusion

Structural analysis identifies invariant states and regions of a Boolean network. Random asynchronous simulations show which destinations are observed from a specified initial condition, while continuous-time stochastic simulations provide information about finite-time behavior across transition-rate assignments. Interpreting these results together helps distinguish properties of the logical model from those dependent on simulation assumptions. Passing a numerical stability test does not establish stationarity.

## CRediT authorship contribution statement

AM and DKA contributed to conceptualization, methodology, analysis, validation, visualization, software development, simulations, and original draft preparation. AA contributed to network curation. GAV contributed to methodology and manuscript revision. DKA contributed to supervision, funding acquisition, and manuscript revision. All authors reviewed and approved the final manuscript.

## Acknowledgements

This work was supported by a Seed Grant (RD/0523-IRCCSH0-024) and Institution of Eminence funding from the Indian Institute of Technology Bombay, India.

## Data and code availability

This study used published biological interactions and computational simulations; no patient-level data were analyzed. The Boolean network rules, perturbation definitions, and simulation settings are provided in the Supplementary Information. The computational codes used in this study will be made available by the corresponding author upon reasonable request. The underlying trajectory-level files used to generate the displayed probability curves are currently unavailable.

## References

[1] M. Kaufman, J. Urbain, and R. Thomas. Towards a logical analysis of the immune response. Journal of Theoretical Biology, 114(4):527–561, 1985.

[2] Rui-Sheng Wang, Assieh Saadatpour, and Reka Albert. Boolean modeling in systems biology: an overview of methodology and applications. Physical Biology, 9(5):055001, 2012.

[3] Julian D. Schwab, Silke D. Kuhlwein, Nensi Ikonomi, Michael Kuhl, and Hans A. Kestler. Concepts in Boolean network modeling: What do they all mean? Computational and Structural Biotechnology Journal, 18:571–582, 2020.

[4] Hannes Klarner, Alexander Bockmayr, and Heike Siebert. Computing maximal and minimal trap spaces of Boolean networks. Natural Computing, 14(4):535–544, 2015.

[5] Hannes Klarner and Heike Siebert. Approximating attractors of Boolean networks by iterative CTL model checking. Frontiers in Bioengineering and Biotechnology, 3:130, 2015.

[6] Assieh Saadatpour, István Albert, and Réka Albert. Attractor analysis of asynchronous Boolean models of signal transduction networks—Journal of Theoretical Biology, 266(4):641–656, 2010.

[7] Philippe Dague. A semantics for Boolean networks consistent with regulatory threshold constraints. Journal of Theoretical Biology, 624:112377, 2026.

[8] N. D. Mendes, R. Henriques, E. Remy, J. Carneiro, P. T. Monteiro, and C. Chaouiya. Estimating attractor reachability in asynchronous logical models. Frontiers in Physiology, 9:1161, 2018.

[9] Van-Giang Trinh, Kyu Hyong Park, Samuel Pastva, and Jordan C. Rozum. Mapping the attractor landscape of Boolean networks with biobalm. Bioinformatics, 41(5):btaf280, 2025.

[10] Kyu Hyong Park and Réka Albert. Succession-diagram-based Markov chains reveal the attractor landscape of asynchronous Boolean networks. npj Systems Biology and Applications, 12:87, 2026.

[11] Gautier Stoll, Eric Viara, Emmanuel Barillot, and Laurence Calzone. Continuous-time Boolean modeling for biological signaling: application of the Gillespie algorithm. BMC Systems Biology, 6(1):116, 2012.

[12] Laurence Calzone, Vincent Noel, Emmanuel Barillot, Guido Kroemer, and Gautier Stoll. Modeling signaling pathways in biology with MaBoSS: From one single cell to a dynamic population of heterogeneous interacting cells. Computational and Structural Biotechnology Journal, 20:5661–5671, 2022.

[13] Mihály Koltai, Vincent Noel, Andrei Zinovyev, Laurence Calzone, and Emmanuel Barillot. Exact solving and sensitivity analysis of stochastic continuous-time Boolean models. BMC Bioinformatics, 21:241, 2020.

[14] Gary Wong, Gary P Kobinger, and Xiangguo Qiu. Characterization of host immune responses in Ebola virus infections. Expert Review of Clinical Immunology, 10(6):781–790, 2014.

[15] Philipp A Ilinykh, Ndongala M Lubaki, Steven G Widen, Lynnsey A Renn, Terence C Theisen, Ronald L Rabin, Thomas G Wood, and Alexander Bukreyev. Different temporal effects of Ebola virus VP35 and VP24 proteins on global gene expression in human dendritic cells. Journal of Virology, 89(15):7567–7583, 2015.

[16] Andrea Rivera and Ilhem Messaoudi. Molecular mechanisms of Ebola pathogenesis. Journal of Leukocyte Biology, 100(5):889–904, 2016.

[17] Laura Falasca, Chiara Agrati, Nicola Petrosillo, Antonino Di Caro, Maria R Capobianchi, Giuseppe Ippolito, and Maria Piacentini. Molecular mechanisms of Ebola virus pathogenesis: focus on cell death. Cell Death & Differentiation, 22(8):1250–1259, 2015.

[18] Alexey Martyushev, Shinji Nakaoka, Kei Sato, Takeshi Noda, and Shingo Iwami. Modeling Ebola virus dynamics: Implications for therapy. Antiviral Research, 135:62–73, 2016.

[19] Laura E Liao, Jonathan Carruthers, Sophie J Smither, CL4 Virology Team, Simon A Weller, Diane Williamson, Thomas R Laws, Isabel Garcia-Dorival, Julian Hiscox, Benjamin P Holder, et al. Quantification of Ebola virus replication kinetics in vitro. PLOS Computational Biology, 16(11):e1008375, 2020.

[20] Irene Balelli, Chloe Pasin, Melanie Prague, Fabien Crauste, Thierry Van Effelterre, Viki Bockstal, Laura Solforosi, and Rodolphe Thiebaut. A model for establishment, maintenance and reactivation of the immune response after vaccination against Ebola virus. Journal of Theoretical Biology, 495:110254, 2020.

[21] Vincent Madelain, France Mentre, Sylvain Baize, Xavier Anglaret, Cédric Laouenan, Lisa Oestereich, Thi Huyen Tram Nguyen, Denis Malvy, Géraldine Piorkowski, Frederik Graw, et al. Modeling favipiravir antiviral efficacy against emerging viruses: from animal studies to clinical trials. CPT: Pharmacometrics & Systems Pharmacology, 9(5):258–271, 2020.

[22] Hiroaki Kitano, Akira Funahashi, Yukiko Matsuoka, and Kanae Oda. Using process diagrams for the graphical representation of biological networks. Nature Biotechnology, 23(8):961–966, 2005.

[23] Akira Funahashi, Mineo Morohashi, Hiroaki Kitano, and Naoki Tanimura. CellDesigner: a process diagram editor for gene-regulatory and biochemical networks. BioSilico, 1(5):159–162, 2003.

[24] Sara Sadat Aghamiri, Vidisha Singh, Aurélien Naldi, Tomáš Helikar, Sylvain Soliman, and Anna Niarakis. Automated inference of Boolean models from molecular interaction maps using CaSQ. Bioinformatics, 36(16):4473–4482, 2020.

[25] St Patrick Reid, Lawrence W Leung, Amy L Hartman, Osvaldo Martinez, Megan L Shaw, Caroline Carbonnelle, Viktor E Volchkov, Stuart T Nichol, and Christopher F Basler. Ebola virus VP24 binds karyopherin α1 and blocks STAT1 nuclear accumulation. Journal of Virology, 80(11):5156–5167, 2006.

[26] Annika Kuhl and Stefan Pohlmann. How Ebola virus counters the interferon system. Zoonoses and Public Health, 59:116–131, 2012.

[27] Aurélien Naldi. BioLQM: A Java Toolkit for the Manipulation and Conversion of Logical Qualitative Models of Biological Networks. Frontiers in Physiology, 9:1605, 2018.

[28] Hannes Klarner, Alexander Bockmayr, and Heike Siebert. Computing symbolic steady states of Boolean networks. In Cellular Automata, volume 8751 of Lecture Notes in Computer Science, pages 561–570. Springer, 2014.

[29] Vidisha Singh, Aurelien Naldi, Sylvain Soliman, and Anna Niarakis. A large-scale Boolean model of the rheumatoid arthritis fibroblast-like synoviocytes predicts drug synergies in the arthritic joint. npj Systems Biology and Applications, 9(1):33, 2023.

[30] Vincent Noël, Aurélien Naldi, Laurence Calzone, Loïc Paulevé, and Denis Thieffry. Reproducible Boolean model analyses and simulations with the CoLoMoTo software suite: a tutorial. Interface Focus, 15(3):20250002, 2025.

[31] Anna Niarakis, Martin Kuiper, Marek Ostaszewski, Rahuman S. Malik Sheriff, Cristina Casals-Casas, Denis Thieffry, Tom C. Freeman, Paul Thomas, Vasundra Touré, Vincent Noël, Gautier Stoll, Julio Saez-Rodriguez, Aurélien Naldi, Eugenia Oshurko, Ioannis Xenarios, Sylvain Soliman, Claudine Chaouiya, Tomáš Helikar, and Laurence Calzone. Setting the basis of best practices and standards for curation and annotation of logical models in biology—highlights of the [BC]2 2019 CoLoMoTo/SysMod workshop. Briefings in Bioinformatics, 22(2):1848–1859, 2021.

[32] Dagmar Waltemath, Richard Adams, Daniel A. Beard, Frank T. Bergmann, Upinder S. Bhalla, et al. Minimum Information About a Simulation Experiment (MIASE). PLOS Computational Biology, 7(4):e1001122, 2011.

[33] Zengguo Cao, Chenchen Liu, Cheng Peng, Yong Ran, Yulin Yao, Gengfu Xiao, Entao Li, Zixi Chen, Xia Chuai, and Sandra Chiu. Ebola virus VP35 perturbs type I interferon signaling to facilitate viral replication. Virologica Sinica, 38(6):922–930, 2023.

[34] Angela R. Harrison, Shawn Todd, Megan Dearnley, Cassandra T. David, Diane Green, Stephen M. Rawlinson, Gough G. Au, Glenn A. Marsh, and Gregory W. Moseley. Antagonism of STAT3 signaling by Ebola virus. PLOS Pathogens, 17(6):e1009636, 2021.

