## Supplemental Files for "Structural and stochastic characterization of Boolean network dynamics in a model of Ebola immunity"


#### Contents



| | | |
|---|---|---|
| **1** | **Supplementary Note S1: Literature selection** | **2** |
| **2** | **Supplementary Note S2: Network definition and topology** | **3** |
| **3** | **Supplementary Note S3: Complete Boolean rules** | **5** |
| **4** | **Supplementary Note S4: Detailed simulation settings** | **10** |
| **5** | **Supplementary Note S5: Perturbation definitions** | **11** |
| **6** | **Supplementary Note S6: Asynchronous seed-control verification** | **11** |
| **7** | **Supplementary Note S7: Numerical stability and classification sensitivity** | **12** |
| **8** | **Supplementary Note S8: Single-VP trap-space structure** | **12** |
| **9** | **Supplementary Note S9: All-node MaBoSS trajectories** | **13** |
| **10** | **Supplementary Note S10: Alternative interferon-signaling gate** | **19** |
| **11** | **Supplementary Note S11: Additional model conditions** | **21** |

### 1 Supplementary Note S1: Literature selection

We searched Google Scholar, Scopus, Web of Science and PubMed for studies of Ebola virus interactions with host immunity published up to 5 August 2026. Search terms included interferon antagonism, VP35, VP24, dendritic cells, macrophages, immune checkpoints and inflammatory responses. We prioritized studies reporting activating or inhibitory interactions over studies reporting associations alone. Reviews helped identify primary studies. Table S1 summarizes the evidence settings used in selection, not numerical confidence scores. Study counts were not model parameters, and evidence for an interaction did not by itself establish the corresponding Boolean gate.

**Table S1:** Evidence hierarchy used to select regulatory interactions. The level indicates the evidence setting, not confidence in the Boolean gate.

| Level | Evidence considered |
| --- | --- |
| A | Human Ebola infection studies |
| B | Infected non-human primates or primary-cell infection studies |
| C | Cell-line studies and viral-protein perturbation experiments |
| D | Established general immune mechanisms where Ebola-specific evidence was unavailable |

Mouse studies and associations without a clear regulatory direction were generally excluded. We considered evidence for an interaction separately from the choice of AND or OR logic, which remained a modeling decision.

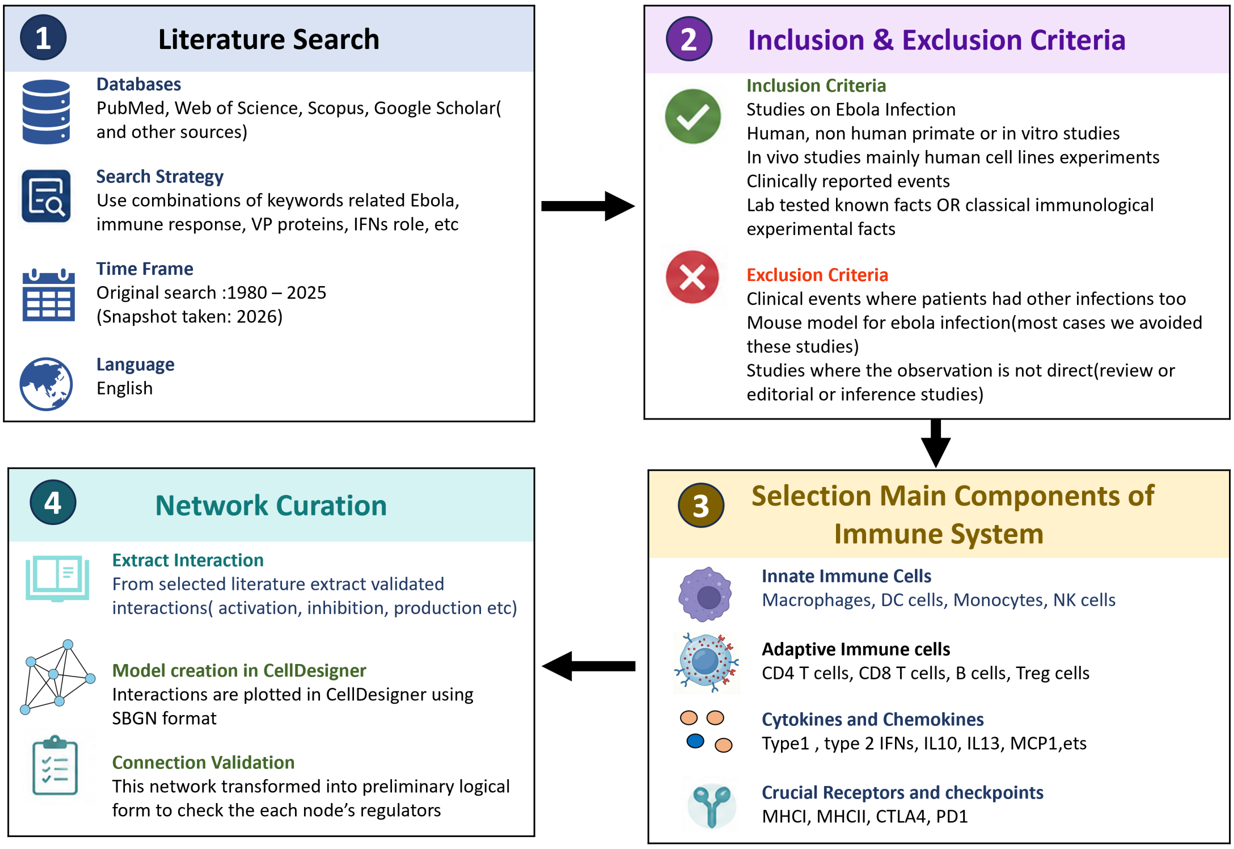



**Figure S1: Literature selection workflow.** Database searches, study screening and extraction of regulatory interactions used to assemble the candidate network. The diagram shows the original 1980–2025 search and a 2026 snapshot; the text states the literature cutoff used in this manuscript.

Biological context for model construction. Ebola-associated immune regulation includes altered interferon responses, dendritic-cell maturation and inflammatory processes [1, 2, 3, 4]. The literature reports distinct regulatory interactions involving VP35 and VP24, as well as effects on interferon-related signaling [5, 6, 7, 8, 9, 10]. These sources motivate the inclusion of the corresponding components; they do not determine all logical gates or validate the dynamics of the assembled model.

### 2 Supplementary Note S2: Network definition and topology

This note lists the nodes and connections used in the final model. Table S2 identifies highly connected nodes, while Table S3 defines the identifiers used in the rules and figures. Degree is a measure of network connectivity and should not be interpreted as a ranking of experimentally established biological importance.

**Table S2:** Top 20 nodes by total degree (the sum of in-degree and out-degree), including all eight nodes tied at degree 7.

| No. | Node | In-degree | Out-degree | Total degree |
|---|---|---|---|---|
| 1 | `TissueDamage` | 5 | 9 | 14 |
| 2 | `MaturemoDCs` | 4 | 9 | 13 |
| 3 | `Inflammation` | 8 | 4 | 12 |
| 4 | `CD4cells` | 4 | 7 | 11 |
| 5 | `IFNGamma` | 4 | 7 | 11 |
| 6 | `M1` | 4 | 7 | 11 |
| 7 | `CytokineStorm` | 8 | 2 | 10 |
| 8 | `MaturecDCs` | 4 | 6 | 10 |
| 9 | `CD8cells` | 4 | 5 | 9 |
| 10 | `GMCSF` | 6 | 3 | 9 |
| 11 | `cytotoxicNKcell` | 4 | 5 | 9 |
| 12 | `pathogen_level` | 6 | 2 | 8 |
| 13 | `IL10` | 2 | 5 | 7 |
| 14 | `M2` | 3 | 4 | 7 |
| 15 | `PD1` | 3 | 4 | 7 |
| 16 | `Th1` | 4 | 3 | 7 |
| 17 | `Th17` | 6 | 1 | 7 |
| 18 | `granzyme` | 6 | 1 | 7 |
| 19 | `perforin` | 6 | 1 | 7 |
| 20 | `type1_IFNs` | 3 | 4 | 7 |

**Table S3:** Identifiers and meanings of the 64 model nodes. Viral particles, immature conventional dendritic cells, and bystander cells are fixed source inputs; the other 61 nodes can change unless clamped.

| No. | Model identifier | Biological meaning |
|---|---|---|
| 1 | `ADCC` | Antibody-Dependent Cellular Cytotoxicity |
| 2 | `Antibodies` | Antibodies |
| 3 | `Basophil` | Basophils |
| 4 | `BystanderCells` | Bystander Cells |
| 5 | `CD4cells` | $CD4^+$ T Cells |
| 6 | `CD8cells` | $CD8^+$ T Cells |
| 7 | `CTLA4` | Cytotoxic T-Lymphocyte Associated Protein 4 |
| 8 | `Costimul` | Co-stimulatory Molecules |
| 9 | `CytokineStorm` | Excessive Pro-inflammatory cytokine release |
| 10 | `DAMPs` | Damage-Associated Molecular Patterns |
| 11 | `GMCSF` | Granulocyte-Macrophage Colony-Stimulating Factor |

**Table S3 continued**

| No. | Model identifier | Biological meaning |
|---:|---|---|
| 12 | `IFNAR` | Type I Interferon Receptor |
| 13 | `IFNGR` | Type II Interferon Receptor |
| 14 | `IFNGamma` | Interferon-$\gamma$ |
| 15 | `IFNg_NK_cell` | NK Cell-Derived Interferon-$\gamma$ |
| 16 | `IL10` | Interleukin-10 |
| 17 | `IL12` | Interleukin-12 |
| 18 | `IL13` | Interleukin-13 |
| 19 | `IL15` | Interleukin-15 |
| 20 | `IL18` | Interleukin-18 |
| 21 | `IL1Beta` | Interleukin-1$\beta$ |
| 22 | `IL21` | Interleukin-21 |
| 23 | `IL23` | Interleukin-23 |
| 24 | `IL4` | Interleukin-4 |
| 25 | `IL6` | Interleukin-6 |
| 26 | `IL8` | Interleukin-8 |
| 27 | `ISG` | Interferon-stimulated genes |
| 28 | `ImmcDCs` | Immature Conventional Dendritic Cells |
| 29 | `Inflammation` | Inflammatory response |
| 30 | `KPNA` | Karyopherin Alpha (Importin-$\alpha$) |
| 31 | `M0` | Unpolarized Macrophage |
| 32 | `M1` | M1 Macrophage |
| 33 | `M2` | M2 Macrophage |
| 34 | `MCP1` | Monocyte Chemoattractant Protein-1 |
| 35 | `MHCI` | Major Histocompatibility Complex Class I |
| 36 | `MHCII` | Major Histocompatibility Complex Class II |
| 37 | `MIP1alpha` | Macrophage Inflammatory Protein-1$\alpha$ |
| 38 | `MaturecDCs` | Mature Conventional Dendritic Cells |
| 39 | `MaturemoDCs` | Mature Monocyte-Derived Dendritic Cells |
| 40 | `Monocytes` | Monocytes |
| 41 | `MxA` | Myxovirus Resistance Protein A |
| 42 | `NKcell` | Natural Killer Cell |
| 43 | `PD1` | Programmed Cell Death Protein 1 |
| 44 | `PlasmaCells` | Plasma Cells |
| 45 | `STAT1_STAT1` | STAT1 homodimer |
| 46 | `STAT1_STAT2` | STAT1–STAT2 heterodimer |
| 47 | `Storm_persist1` | Cytokine storm persistence (model-defined intermediate state, Stage 1) |
| 48 | `SustainedStorm` | Sustained cytokine storm (model-defined persistent state) |
| 49 | `TGFBeta` | Transforming Growth Factor-$\beta$ |
| 50 | `TNFalpha` | Tumor Necrosis Factor-$\alpha$ |
| 51 | `Tfh` | T Follicular Helper Cells |
| 52 | `Th1` | Type 1 Helper T Cells |
| 53 | `Th17` | Type 17 Helper T Cells |
| 54 | `Th2` | Type 2 Helper T Cells |
| 55 | `TissueDamage` | Host Tissue Damage |
| 56 | `Tregs` | Regulatory T Cells |
| 57 | `cytotoxicNKcell` | Cytotoxic Natural Killer Cell |
| 58 | `granzyme` | Granzyme |
| 59 | `pathogen_level` | Pathogen-persistence output ($Y_{\text{path}}$; binary model indicator) |
| 60 | `perforin` | Perforin |
| 61 | `type1_IFNs` | Type I Interferons (IFN-$\alpha/\beta$) |
| 62 | `virions` | Ebola Virions |

**Table S3 continued**

| No. | Model identifier | Biological meaning |
| ---: | --- | --- |
| 63 | `vp24` | Ebola Virus Protein 24 |
| 64 | `vp35` | Ebola Virus Protein 35 |

`Storm_persist1` and `SustainedStorm`: These two variables are modelling constructs introduced to distinguish different aspects of cytokine storm persistence. They do not represent experimentally calibrated or clinically established stages of cytokine storm.

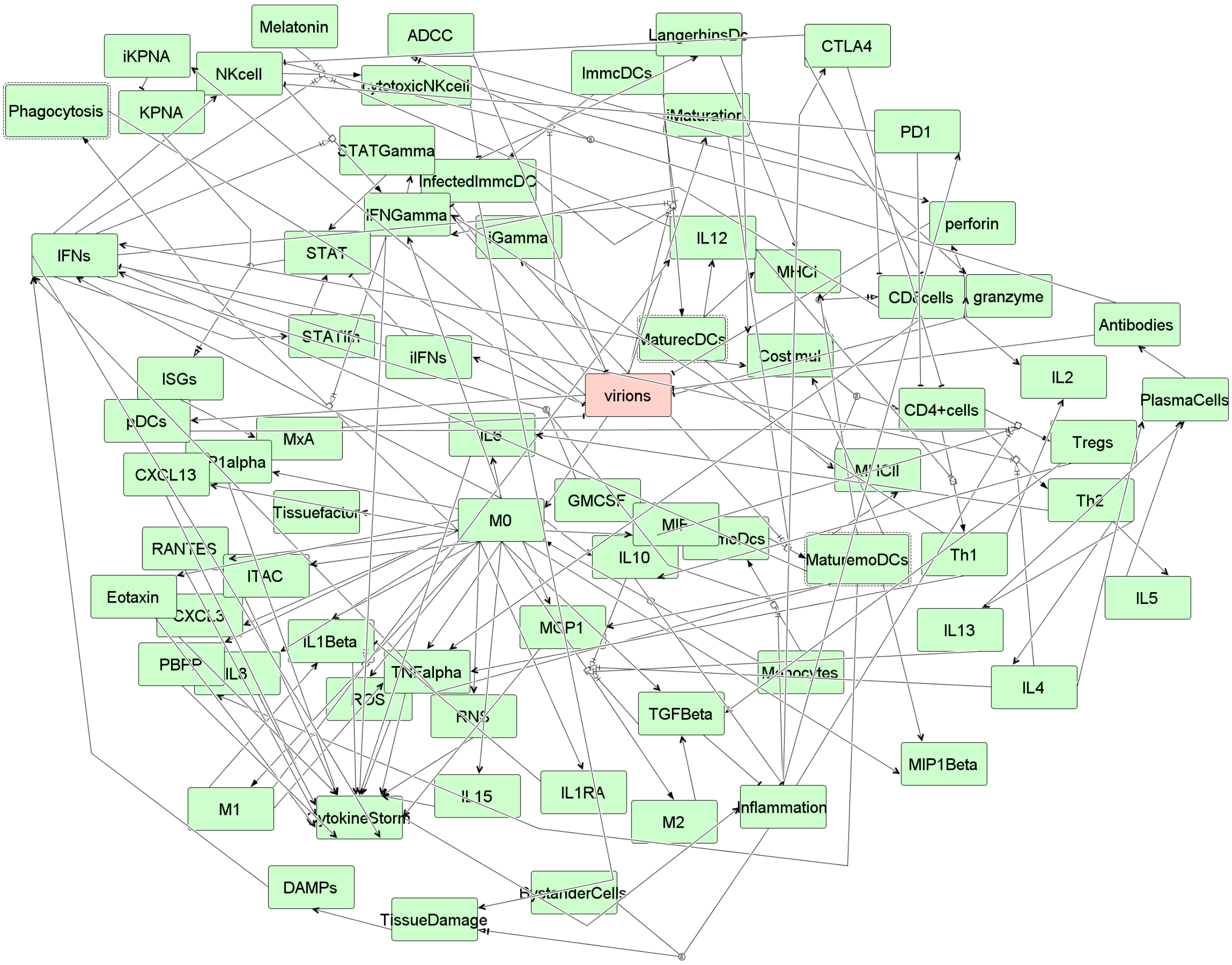


**Figure S2: CellDesigner interaction map.** This diagram documents an intermediate stage of model construction and includes some nodes absent from the final 64-node network [11, 12].

### 3 Supplementary Note S3: Complete Boolean rules

Table S4 contains the complete rules for all 64 nodes. The operators `&`, `|`, and `!` mean AND, OR, and NOT. We retain the original node identifiers so the table matches the implementation. The accompanying biological descriptions explain why inputs were included. These are the rules used for the reported simulations.

**Table S4:** Boolean update rules and biological rationale. `&` = AND, `|` = OR, `!` = NOT.

<table>
<thead>
<tr><th>No.</th><th>Node</th><th>Boolean rule</th><th>Biological interpretation</th></tr>
</thead>
<tbody>
<tr><td>1</td><td>ADCC</td><td>Antibodies & cytotoxicNKcell</td><td>Antibody-dependent cellular cytotoxicity links antibodies to cytotoxic immune cells, including NK cells, for target-cell killing [13, 14, 15, 16].</td></tr>
<tr><td>2</td><td>Antibodies</td><td>PlasmaCells</td><td>Plasma cells produce antibodies; IL-21 supports their differentiation [17, 18].</td></tr>
<tr><td>3</td><td>Basophil</td><td>GMCSF & Inflammation</td><td>Inflammation and GM-CSF are used as joint inputs for basophil activation in this simplified rule [19].</td></tr>
<tr><td>4</td><td>BystanderCells</td><td>1</td><td>Fixed source node.</td></tr>
<tr><td>5</td><td>CD4cells</td><td>(Costimul & MHCII) & !(CTLA4 & PD1)</td><td>CD4 T-cell activation requires antigen presentation and costimulation; the checkpoint pair inhibits activation [20].</td></tr>
<tr><td>6</td><td>CD8cells</td><td>(Costimul & MHCI) & !(CTLA4 & PD1)</td><td>CD8 T-cell activation requires antigen presentation and costimulation; the checkpoint pair inhibits activation [21, 22, 23].</td></tr>
<tr><td>7</td><td>CTLA4</td><td>(Tregs | CD4cells) & Inflammation</td><td>Checkpoint expression follows activation of CD4 or regulatory T cells in an inflammatory setting [24, 25, 26, 27].</td></tr>
<tr><td>8</td><td>Costimul</td><td>MaturecDCs | MaturemoDCs</td><td>Mature dendritic cells provide the modeled T-cell costimulation signal [24, 16, 21, 28, 23].</td></tr>
<tr><td>9</td><td>CytokineStorm</td><td>IL1Beta & IL6 & IL8 & IL15 & TNFalpha & IFNGamma & (MCP1 & MIP1alpha)</td><td>Selected inflammatory mediators jointly indicate cytokine-storm activity in this simplified rule [29, 30, 31].</td></tr>
<tr><td>10</td><td>DAMPs</td><td>TissueDamage</td><td>DAMP release is a proxy for tissue injury [29, 32, 33, 34].</td></tr>
<tr><td>11</td><td>GMCSF</td><td>(Th1 | (Th17 & IL1Beta)) & !(IL10 & TGFBeta & !TissueDamage)</td><td>The rule combines Th1/Th17 activation with inhibitory IL-10/TGF-$\beta$ signaling that depends on modeled tissue damage [35, 19, 36].</td></tr>
<tr><td>12</td><td>IFNAR</td><td>type1_IFNs</td><td>Type I interferons activate IFNAR, initiating cytokine-dependent JAK–STAT signaling [37, 38, 39].</td></tr>
<tr><td>13</td><td>IFNGR</td><td>IFNGamma</td><td>The type II interferon receptor (IFNGR) is activated by IFN-$\gamma$ and initiates JAK–STAT signaling [39, 40].</td></tr>
<tr><td>14</td><td>IFNGamma</td><td>(CD8cells | Th1 | IFNg_NK_cell) & !M2</td><td>IFN-$\gamma$ arises from activated T- and NK-cell pathways; M2 inhibits the modeled output [41, 40, 20, 42, 43, 44].</td></tr>
</tbody>
</table>

**Table S4 continued from previous page**

| No. | Node | Boolean rule | Biological interpretation |
|---:|---|---|---|
| 15 | `IFNg_NK_cell` | `cytotoxicNKcell & !(IL10 & !TissueDamage)` | Represents IFN-$\gamma$ production by cytotoxic NK cells, negatively regulated by IL-10 in the absence of tissue injury. |
| 16 | `IL10` | `Tregs \| TissueDamage` | IL-10 is produced by regulatory T cells and is induced during tissue injury, representing dysregulated cytokine regulation [45, 46]. |
| 17 | `IL12` | `MaturecDCs` | Mature conventional dendritic cells produce IL-12 [47, 48]. |
| 18 | `IL13` | `Th2` | Th2 activation drives IL-13 [16, 49]. |
| 19 | `IL15` | `Monocytes` | Monocytes release IL-15 [50, 51]. |
| 20 | `IL18` | `MaturemoDCs \| M1` | Mature monocyte-derived DCs or M1 macrophages produce IL-18 [46]. |
| 21 | `IL1Beta` | `M1 & !M2` | IL-1$\beta$ production is promoted by M1 polarization and constrained by M2-associated inhibitory cytokine signaling [35, 45, 52]. |
| 22 | `IL21` | `Tfh` | T-follicular-helper cells produce IL-21 [50, 53, 54]. |
| 23 | `IL23` | `MaturecDCs \| MaturemoDCs` | Mature dendritic cells produce IL-23 [55, 56]. |
| 24 | `IL4` | `Th2 \| Basophil` | Th2 cells or basophils produce IL-4 [54, 49]. |
| 25 | `IL6` | `M1 & !M2` | IL-6 is promoted by M1 polarization and constrained by M2-associated inhibitory signaling [57, 31, 58, 59]. |
| 26 | `IL8` | `M1 \| MaturemoDCs` | M1 or mature monocyte-derived DCs produce IL-8 [57, 31]. |
| 27 | `ISG` | `KPNA & (STAT1_STAT2\|STAT1_STAT1)` | ISG expression depends on KPNA-mediated nuclear import of IFN-activated STAT homo- or heterodimers [8, 39, 40] |
| 28 | `ImmcDCs` | `1` | Fixed source node representing immature conventional dendritic cells present in the system in the absence of pathogen stimulation. |
| 29 | `Inflammation` | `(((IL1Beta \| IL6) & (MCP1 \| MIP1alpha) & (TNFalpha & IFNGamma)) \| CytokineStorm) & !M2` | Selected cytokines and chemokines activate inflammation, while M2 provides inhibition [43, 42, 4]. |
| 30 | `KPNA` | `1 & !vp24` | KPNA-dependent STAT1 nuclear import is blocked by VP24 [60, 8, 9, 61]. |
| 31 | `M0` | `Monocytes & virions` | This rule represents monocyte-derived macrophages becoming available under viral exposure [42, 62]. |
| 32 | `M1` | `(GMCSF \| IFNGamma \| DAMPs) & M0` | M1 activity requires macrophages and is favored by IFN-$\gamma$, GM-CSF, or damage signals [29, 43, 42, 63]. |

**Table S4 continued from previous page**

| No. | Node | Boolean rule | Biological interpretation |
|---:|---|---|---|
| 33 | `M2` | `M0 & (IL13 \| IL4)` | The rule represents M2-associated macrophage activity when M0 is present with IL-13 or IL-4 signaling [43, 42]. |
| 34 | `MCP1` | `M1 \| MaturemoDCs` | M1 or mature monocyte-derived DCs produce MCP-1 [64, 65, 63]. |
| 35 | `MHCI` | `(MaturecDCs \| (MaturemoDCs & IL12)) & ISG` | MHC-I presentation requires dendritic-cell input together with the modeled IFN response [16, 66, 28]. |
| 36 | `MHCII` | `(MaturecDCs \| MaturemoDCs) & IFNGR & KPNA` | MHC-II presentation requires mature dendritic cells and IFN-$\gamma$/KPNA signaling [16, 28, 20]. |
| 37 | `MIP1alpha` | `M1 \| MaturemoDCs` | M1 or mature monocyte-derived DCs produce MIP-1$\alpha$[65, 64]. |
| 38 | `MaturecDCs` | `ImmcDCs & (virions \| type1_IFNs) & !vp35` | Conventional dendritic-cell maturation is supported by exposure to virions or type I IFN and inhibited by VP35 [67, 68]. |
| 39 | `MaturemoDCs` | `((GMCSF \| type1_IFNs) & Monocytes) & !vp35` | Monocyte-derived dendritic-cell maturation follows inflammatory inputs and is inhibited by VP35 [59, 4, 20]. |
| 40 | `Monocytes` | `1 & virions` | Constitutive monocyte source conditioned on viral input. |
| 41 | `MxA` | `ISG` | MxA represents an interferon-induced antiviral effector [39, 69, 70, 5, 37]. |
| 42 | `NKcell` | `type1_IFNs & !(CTLA4 & PD1)` | The rule uses Type I interferon signaling to activate NK cells and jointly active CTLA4 and PD1 as an inhibitory condition [4, 39, 71]. |
| 43 | `PD1` | `(CD4cells \| CD8cells) & SustainedStorm` | PD-1 is a co-inhibitory receptor expressed on activated T cells during persistent inflammation, represented by the sustained cytokine-storm variable. [18, 23, 53]. |
| 44 | `PlasmaCells` | `IL21` | IL-21 promotes plasma-cell differentiation and maturation [53]. |
| 45 | `STAT1_STAT1` | `IFNGR` | IFN-$\gamma$ receptor activation triggers STAT1 phosphorylation and homodimer formation. [8, 40]. |
| 46 | `STAT1_STAT2` | `IFNAR` | Type I interferon receptor activation triggers STAT1 and STAT2 phosphorylation and heterodimer formation. [8, 40, 38]. |
| 47 | `Storm_persist1` | `CytokineStorm` | Modeling node representing the persistence of the cytokine storm state. |

**Table S4 continued from previous page**

<table>
<tr><th>No.</th><th>Node</th><th>Boolean rule</th><th>Biological interpretation</th></tr>
<tr><td>48</td><td>SustainedStorm</td><td>Storm_persist1 & !(TGFBeta | (IL10 & !TissueDamage))</td><td>Sustained inflammation depends on ineffective IL-10/TGF-$\beta$ regulation in the chosen gate [27, 72].</td></tr>
<tr><td>49</td><td>TGFBeta</td><td>Tregs</td><td>Regulatory T cells can produce TGF-$\beta$ [25].</td></tr>
<tr><td>50</td><td>TNFalpha</td><td>CD8cells | M1 | Th1 | cytotoxicNKcell</td><td>TNF-$\alpha$ is supplied by selected T-cell, macrophage, and NK-cell pathways [58, 1, 44, 71].</td></tr>
<tr><td>51</td><td>Tfh</td><td>CD4cells & (IL12 | IL21 | (IL6 & !TissueDamage))</td><td>Activated CD4 T cells differentiate toward Tfh under selected cytokine inputs [53, 54].</td></tr>
<tr><td>52</td><td>Th1</td><td>(CD4cells & (IL12 | IFNGamma)) & !IL4</td><td>Th1 differentiation is promoted by IL-12 or IFN-$\gamma$ and negatively regulated by IL-4, representing reciprocal regulation between Th1 and Th2 programs [49, 16, 73].</td></tr>
<tr><td>53</td><td>Th17</td><td>(CD4cells & ((IL6 & TGFBeta) | IL23)) & !(IFNGamma | IL4)</td><td>Th17 differentiation follows IL-6/TGF-$\beta$ or IL-23 inputs and is inhibited by IFN-$\gamma$/IL-4 [16, 74, 73].</td></tr>
<tr><td>54</td><td>Th2</td><td>(CD4cells & IL4) & !IFNGamma</td><td>Th2 differentiation is promoted by IL-4 and negatively regulated by IFN-$\gamma$, representing reciprocal regulation with the Th1 programme [49, 16, 73].</td></tr>
<tr><td>55</td><td>TissueDamage</td><td>(BystanderCells & Inflammation & SustainedStorm) | (virions & !MxA)</td><td>Tissue damage follows sustained inflammation or the viral-input branch without MxA [39, 69, 5, 37].</td></tr>
<tr><td>56</td><td>Tregs</td><td>CD4cells & Inflammation</td><td>This rule links regulatory T-cell activity to activated CD4 T cells and inflammation [75, 76, 77].</td></tr>
<tr><td>57</td><td>cytotoxicNKcell</td><td>(IL12&IL18&NKcell)&!PD1</td><td>NK cells acquire cytotoxic effector activity in the presence of IL-12 and IL-18, with PD1 providing negative regulation [78, 71].</td></tr>
<tr><td>58</td><td>granzyme</td><td>CD8cells | ((cytotoxicNKcell & IL15) & !(IL10 & TGFBeta & !TissueDamage))</td><td>CD8 and NK-cell pathways activate granzyme; the modeled IL-10/TGF-$\beta$ inhibition depends on tissue damage [78, 16, 28, 21, 36].</td></tr>
<tr><td>59</td><td>perforin</td><td>CD8cells | ((cytotoxicNKcell & IL15) & !(IL10 & TGFBeta & !TissueDamage))</td><td>Perforin shares the granzyme rule and represents the pore-forming component of cytotoxic killing.</td></tr>
<tr><td>60</td><td>type1_IFNs</td><td>MaturemoDCs | MaturecDCs | DAMPs</td><td>Dendritic cells and damage signals provide the modeled type I IFN inputs [79, 14, 23, 30].</td></tr>
<tr><td>61</td><td>virions</td><td>1</td><td>Fixed source node representing the presence of viral particles.</td></tr>
<tr><td>62</td><td>vp24</td><td>pathogen_level</td><td>VP24 suppresses karyopherin-dependent STAT1 nuclear import [2, 8, 9, 80].</td></tr>
</table>

**Table S4 continued from previous page**

| No. | Node | Boolean rule | Biological interpretation |
|---|---|---|---|
| 63 | `vp35` | `pathogen_level` | VP35 inhibits interferon induction and dendritic-cell maturation [67, 81, 6, 82]. |
| 64 | `pathogen_level` | `virions & !((ADCC | Antibodies) | (granzyme & perforin & !TissueDamage))` | Binary pathogen-persistence output $Y_{\text{path}}$. In this rule, antibodies alone or granzyme plus perforin without tissue damage can turn the output OFF. Because ADCC already requires antibodies, the OR combination of ADCC and antibodies is logically equivalent to antibodies alone. |

### 4 Supplementary Note S4: Detailed simulation settings

The following settings were used for the structural and stochastic analyses. The asynchronous and MaBoSS simulations share the Boolean rules, but their time axes and outcomes differ.

**Structural analysis:** Condition-specific clamps were applied before computing fixed points and trap spaces. A strongly connected component is a set of nodes in which each node is reachable from every other node by directed paths. It describes feedback-connected structure, not a stable dynamic state. BioLQM was run in `colomoto-docker:2025-03-01`. Analyses used BioLQM, MaBoSS, Python, NetworkX, pandas, and Matplotlib.

**Asynchronous simulations:** The three fixed source inputs started ON, and the other 61 nodes started OFF. We then applied the condition-specific clamps. At each update attempt, one node not subject to a condition-specific clamp was selected uniformly at random. Constant source nodes could be selected, but their values did not change. We ran 7,000 trajectories per condition with seed 42 and a limit of 30,000 attempts per trajectory. A run stopped at a fixed point, after 1,000 attempts without visiting a new global state (the recurrence diagnostic), or at the update limit. In the primary VP24-removal condition, 836 trajectories triggered the diagnostic and 5,898 reached the iteration limit. Both were classified as unconfirmed destinations. All other primary trajectories and all alternative-gate trajectories reached fixed points. Figures express time as dimensionless rounds of 64 attempted updates. A round does not guarantee selection of every node. For selected destination frequencies, two-sided 95% Wilson score confidence intervals used all 7,000 runs as the denominator. Under binomial sampling assumptions, the intervals quantify finite trajectory-sampling uncertainty for this procedure, not uncertainty in the boolean rules or biological outcomes. They are not tests of differences between conditions.

**MaBoSS rate sampling.** The continuous-time simulations used the same initialization as the asynchronous simulations: the three fixed source nodes started ON, and the other 61 nodes started OFF before applying condition-specific clamps. We used 100,000 rate sets per condition. Activation and inactivation rates were sampled independently from a log-uniform distribution on $[10^{-2}, 10^{2}]$ using master seed 100,000. Uniform sampling was applied to the base-10 logarithm of each eligible rate, not to the rate itself. Equal-width intervals on the logarithmic scale have equal probability. The three fixed source nodes and the pathogen-output node were excluded from sampling. The pathogen-output node retained unit activation and inactivation rates. For a given rate-set ID, nodes sampled in both conditions retained the same sampled rates. Condition-specific clamped-node parameters were omitted from the applied rate sets, and clamped nodes remained fixed. The sampled parameters were held fixed within each stochastic ensemble. All continuous-time MaBoSS simulations used an internal seed of 100 and a single thread.

**Screening runs.** For each rate set, MaBoSS internally generated 10,000 stochastic trajectories with a maximum model time of 300. Node activation probabilities were estimated over 5-model-time-unit recording intervals. The estimated probability that $Y_{\text{path}}$ was ON over the final recorded interval determined whether the rate set was low-pathogen, intermediate, or high-pathogen. The screening counts describe fractions of sampled rate sets under the specified distribution, not fractions of individual trajectories. The distribution was not fitted to biological kinetic measurements.

**Whole-network stability runs.** For the same rate-set IDs, MaBoSS internally generated 10,000 stochastic trajectories per rate set, using a maximum model time of 5,500 and a recording interval of 100 model-time units. A rate set passed the stability test if every node's activation probability differed by less than 0.01 between the intervals indexed by $t_{\text{mid}} = 2700$ and $t_{\text{final}} = 5400$. In the dual VP-removal condition, we reassessed the rate sets that failed the initial test. The extended protocol used a maximum model time of 50,000 and a recording interval of 400. We applied the same criterion to the intervals indexed by 24,800 and 49,600. The extended protocol changes both the simulation horizon and the recording interval. The cumulative count combines the rate sets that passed the initial test with those that passed on retesting. It does not estimate the proportion of all rate sets that would pass the extended test. The diagnostic compares estimated marginal probabilities in two recording intervals. It does not establish stability throughout the intervening period, stationarity of the joint state distribution, or entry into a mathematical attractor.

**Trajectory figures.** The trajectory figures include only rate sets that passed the initial stability test. All eligible low-pathogen sets were retained, and up to 15,000 eligible sets were sampled from each of the intermediate- and high-pathogen groups using sampling seed 42. The reported trajectory simulation protocol uses a maximum model time of 300 and a recording interval of 5 model-time units. However, the archived trajectory-rerun notebook contains a different active configuration, and the original run-specific records are unavailable to verify the settings used for the displayed curves. Screening labels are retained.

### 5 Supplementary Note S5: Perturbation definitions

Table S5 gives the exact names and persistent node clamps used in each simulation condition. The three source inputs remain ON under all conditions. The listed clamps are idealized changes in model state and are not intended to represent clinically achievable interventions.

**Table S5:** Condition classes and their corresponding clamps. Viral particles, immature conventional dendritic cells, and bystander cells are held ON in all conditions.

| Condition | Additional Clamps (Node = 1 or 0) |
| --- | --- |
| `Basal_condition` | None |
| `CTLA4_0_PD1_1` | `CTLA4`=0, `PD1`=1 |
| `CTLA4_1_PD1_0` | `CTLA4`=1, `PD1`=0 |
| `CTLA4_1_PD1_1` | `CTLA4`=1, `PD1`=1 |
| `IFNGamma_1_type1_IFNs_1` | `IFNGamma`=1, `type1_IFNs`=1 |
| `M1_1_M2_0` | `M1`=1, `M2`=0 |
| `M1_M2_both_0` | `M1`=0, `M2`=0 |
| `M1_M2_both_1` | `M1`=1, `M2`=1 |
| `vp_removal` | `vp35`=0, `vp24`=0 |
| `vp35_0` | `vp35`=0 |
| `vp24_0` | `vp24`=0 |

### 6 Supplementary Note S6: Asynchronous seed-control verification

Main-text Table 2 reports the primary asynchronous results. We repeated the VP35-only condition to check how much the number of clearance-compatible destinations changed with the random update sequence. The two unseeded runs differed slightly, whereas the two seed-42 runs gave the same counts (Table S6). This is a Monte Carlo variability check and does not validate the underlying network rules.

**Table S6:** VP35-removal counts across repeat runs. Each run comprised 7,000 asynchronous trajectories.

| Seed | Run | Trajectories | Persistence | Clearance |
|---|---|---|---|---|
| Random (No Seed) | Run A | 7000 | 6669 (95.3%) | 331 (4.7%) |
| Random (No Seed) | Run B | 7000 | 6670 (95.3%) | 330 (4.7%) |
| Fixed (Seed = 42) | Run A | 7000 | 6678 (95.4%) | 322 (4.6%) |
| Fixed (Seed = 42) | Run B | 7000 | 6678 (95.4%) | 322 (4.6%) |

### 7 Supplementary Note S7: Numerical stability and classification sensitivity

The main screening analysis used probability cutoffs of 0.2/0.8. To assess sensitivity to these definitions, we applied cutoff pairs of 0.1/0.9 and 0.3/0.7 to the same 100,000 final recorded probabilities per condition. This reassigns rate sets to screening groups without changing the underlying simulations. Table S7 reports group sizes for the five main conditions. The comparison concerns screening labels, not fixed-point destinations. It does not test alternative rate-sampling distributions.

**Table S7:** Sensitivity of the pathogen-persistence screening groups to alternative cutoffs (main five conditions, 100,000 rate sets each).

| OFF/ON thresholds | Condition | Low | Intermediate | High |
|---|---|---|---|---|
| 0.1/0.9 | Basal | 14 | 7387 | 92599 |
| | Type I IFN=1, IFN-$\gamma$=1 | 191 | 18841 | 80968 |
| | VP35=0, VP24=0 | 66310 | 33554 | 136 |
| | VP35=0 | 368 | 34695 | 64937 |
| | VP24=0 | 229 | 28192 | 71579 |
| 0.3/0.7 | Basal | 164 | 1934 | 97902 |
| | Type I IFN=1, IFN-$\gamma$=1 | 1165 | 6343 | 92492 |
| | VP35=0, VP24=0 | 89109 | 9809 | 1082 |
| | VP35=0 | 2755 | 14441 | 82804 |
| | VP24=0 | 2014 | 11716 | 86270 |

**Table S8:** Extended whole-network numerical stability after dual VP removal. The initial test compared recording intervals labeled 2,700 and 5,400; the extended test compared intervals labeled 24,800 and 49,600. Initial and cumulative percentages use the original screening-group sizes, whereas newly stable percentages use only the initially failed sets in each group. Group sizes appear in main-text Table 2.

| Group | Initial test | New in extended test | Cumulative |
|---|---|---|---|
| Low-pathogen | 62,957 (77.24%) | 14,171 (76.40%) | 77,128 (94.63%) |
| Intermediate | 6,006 (33.31%) | 8,859 (73.68%) | 14,865 (82.45%) |
| High-pathogen | 64 (13.73%) | 85 (21.14%) | 149 (31.97%) |
| **Total** | **69,027 (69.03%)** | **23,115 (74.63%)** | **92,142 (92.14%)** |

### 8 Supplementary Note S8: Single-VP trap-space structure

VP35 removal permits both persistence- and clearance-compatible fixed points, whereas VP24 removal permits a clearance-compatible fixed point and a persistence-compatible minimal trap space containing 17 free variables (Figure S3). These structural results identify possible dynamical outcomes rather than their reachability frequencies.

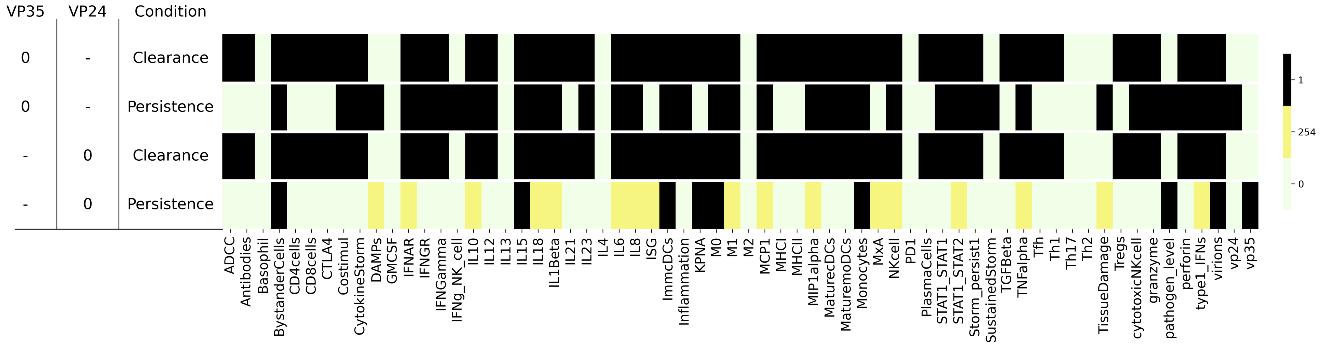


**Figure S3: Single VP protein removal.** The panels show permitted states, not how often they are reached. The persistence-compatible VP24-removal row is a non-singleton trap space. The color-key value 254 denotes an unspecified variable, not a third Boolean value. Main-text Table 2 gives asynchronous destination counts and MaBoSS screening groups.

In the primary VP24-removal simulations, 266 of 7,000 trajectories (3.8%) reached a fixed point, whereas 6,734 (96.2%) had unconfirmed destinations. In a separate analysis, we monitored trap-space membership with a maximum of 100,000 attempted updates. Of 7,000 trajectories, 266 reached the fixed point and 6,734 entered and remained within the non-singleton trap space, without reaching a fixed point within the observation limit.

Failure to reach a fixed point within a finite simulation does not necessarily imply failure to enter an invariant region. Entry into a verified trap space establishes confinement within that region under the permitted dynamics, whereas a recurrence flag alone does not establish an attractor. The exact attractors within the non-singleton trap space were not determined. The primary asynchronous counts in main-text Table 2 and the results of the separate monitoring analysis should be interpreted using their respective stopping protocols.

### 9 Supplementary Note S9: All-node MaBoSS trajectories

Figures S4–S9 show mean recorded node probabilities across the selected rate sets that passed the initial stability test (selection procedure in Note S4). The rate sets are grouped by their original screening outcome. Shaded bands represent the mean $\pm$ one population standard deviation, clipped to $[0, 1]$. The dispersion includes differences across the selected rate assignments and finite stochastic sampling variation. It is not a confidence interval, and the curves do not summarize the entire screening population. For visualization, the horizontal axes of the all-node trajectory grids (Figures S4–S9) are restricted to approximately the first 100 model-time units.

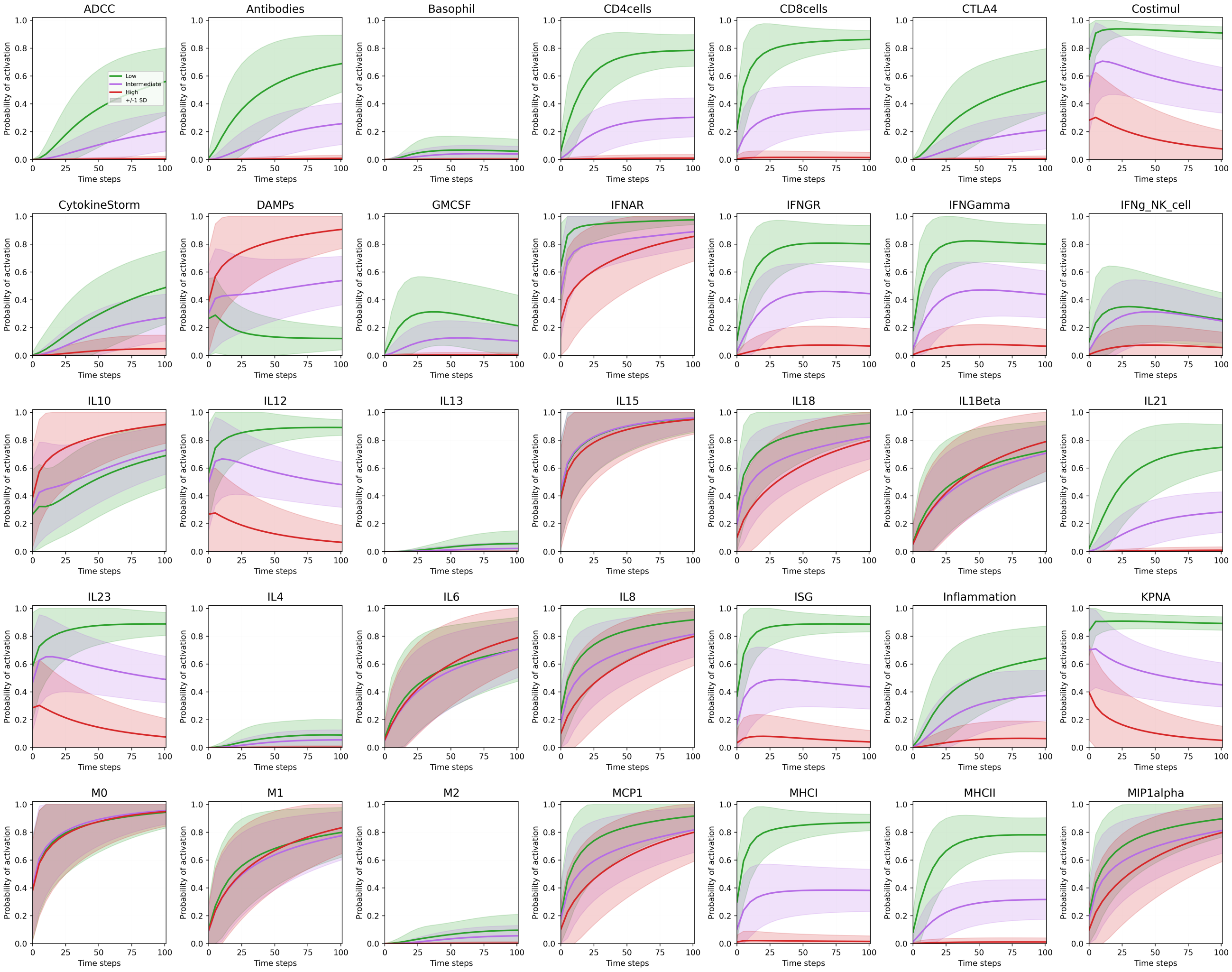


**Figure S4: All-node mean trajectories (basal condition).** Curves summarize selected rate sets passing the initial stability test, grouped by the original screening outcome; shaded bands show the dispersion described in Note S9.

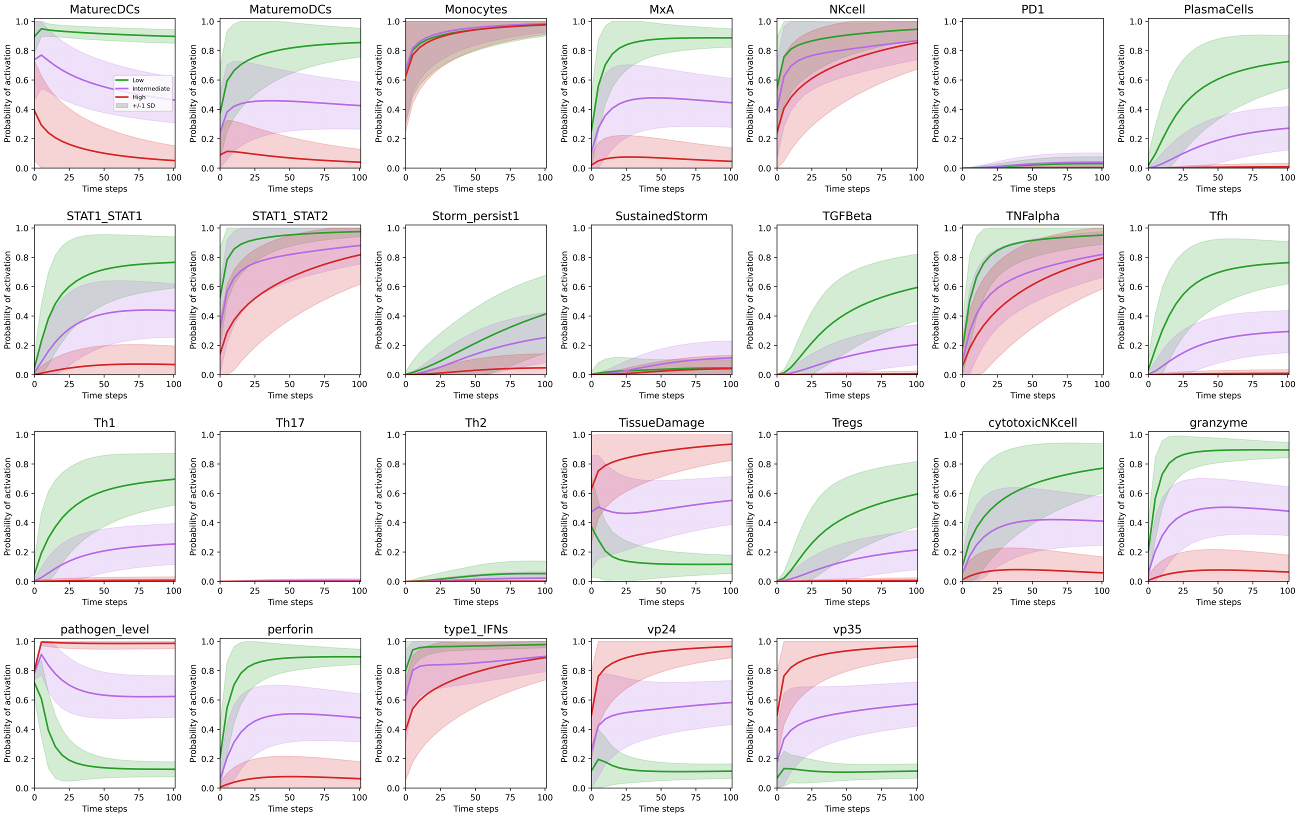


**Figure S5: Basal trajectories (continued).** Remaining nodes, with the same screening groups and shading as Figure S4.

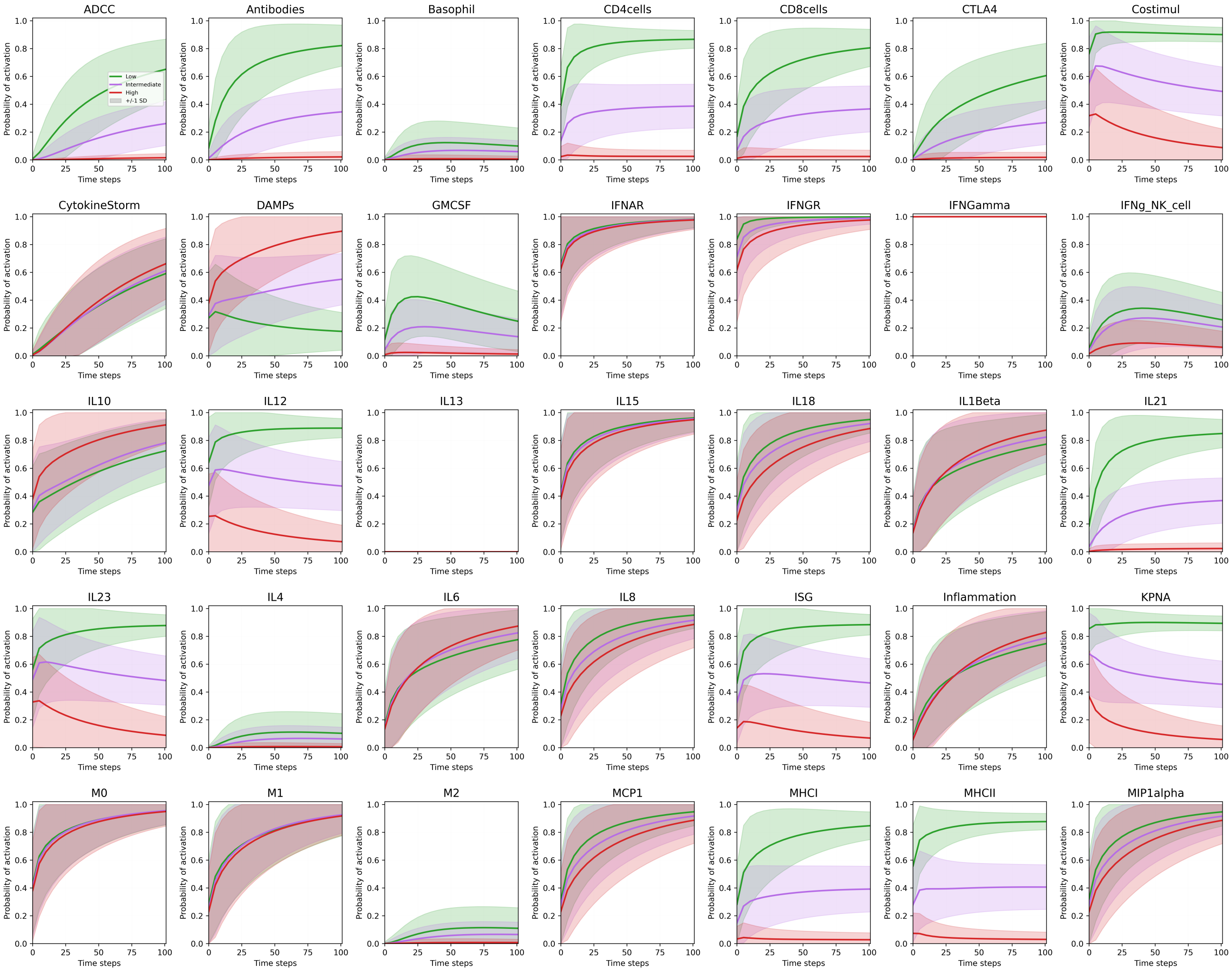


**Figure S6: All-node mean trajectories (combined interferon).** Curves summarize selected rate sets passing the initial stability test, grouped by the original screening outcome; shaded bands show the dispersion described in Note S9.

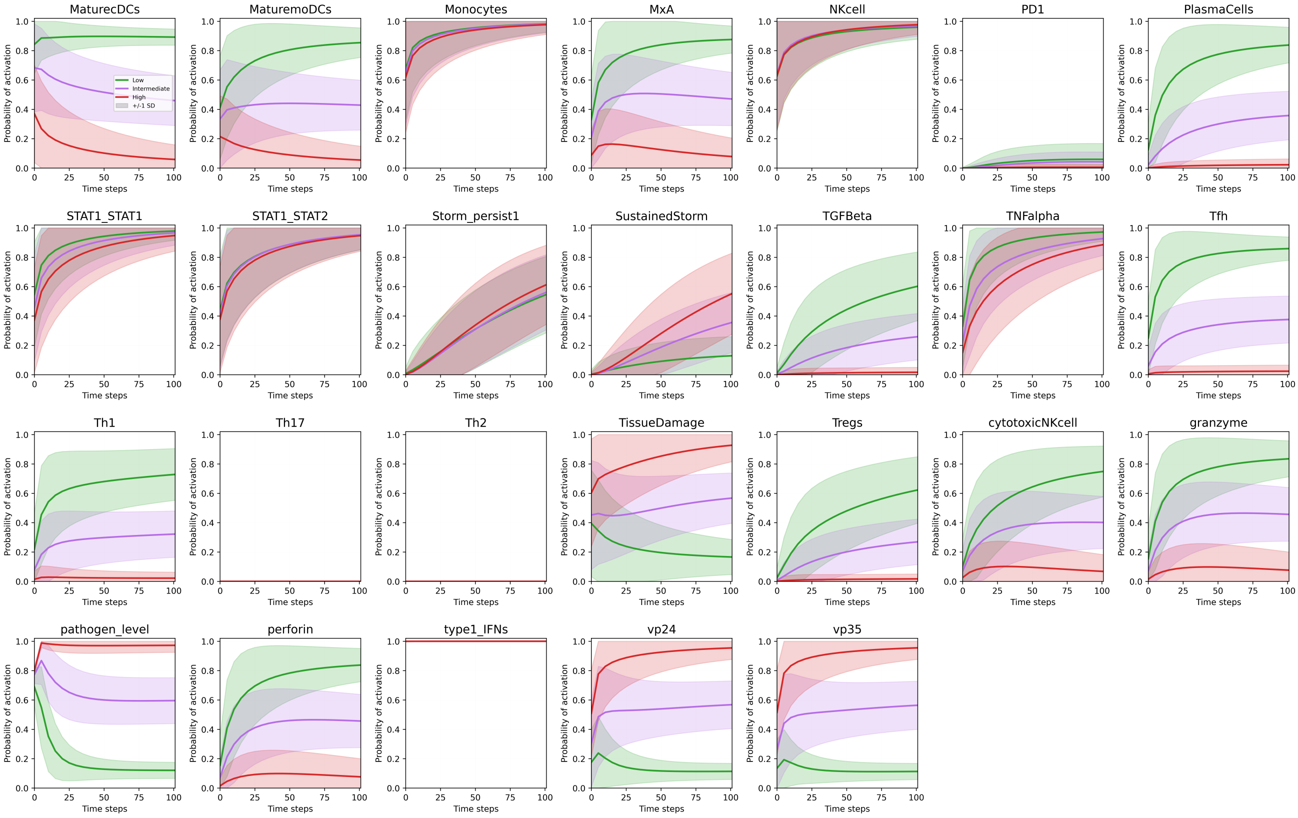


**Figure S7: Combined-interferon trajectories (continued).** Remaining nodes, with the same conventions as Figure S6.

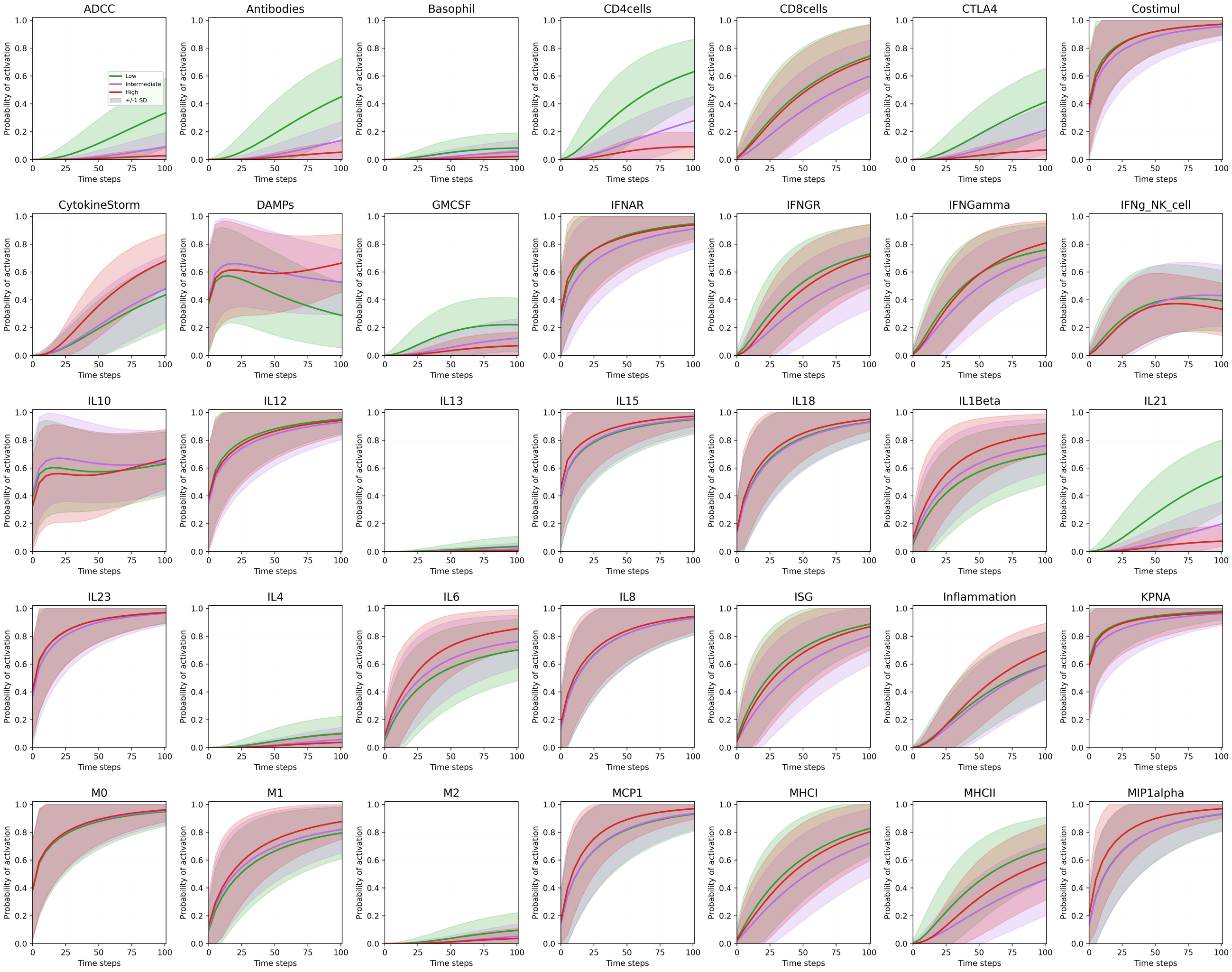


**Figure S8: All-node trajectories after dual VP35/VP24 removal.** Curves summarize selected rate sets passing the initial stability test, grouped by their original pathogen screening category; shaded bands show the dispersion described in Note S9.

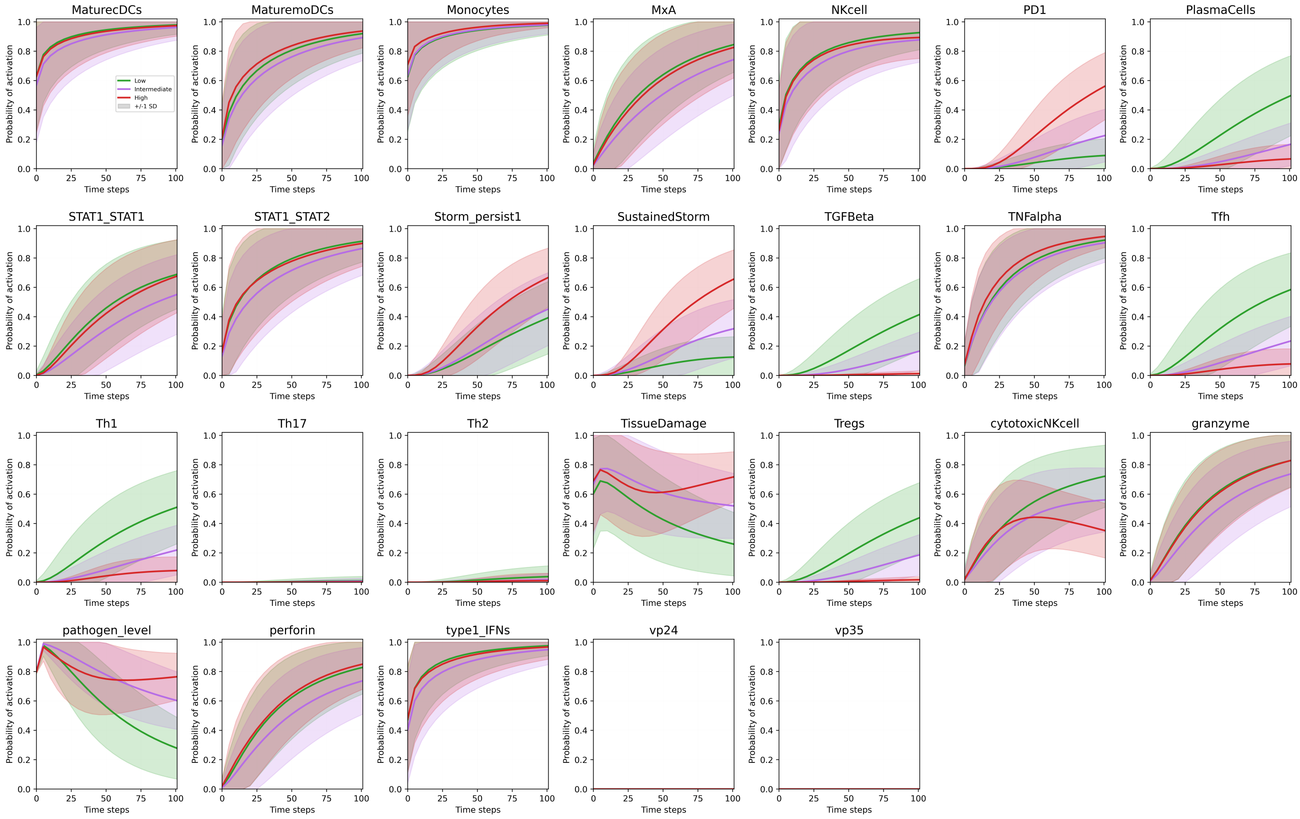


**Figure S9: All-node trajectories after dual VP35/VP24 removal (continued).** Remaining nodes, shown with the same groups and plotting convention as Figure S8.

### 10 Supplementary Note S10: Alternative interferon-signaling gate

The model represents type I and type II interferon signaling using distinct STAT dimers: the STAT1–STAT2 heterodimer for IFNAR signaling and the STAT1 homodimer for IFNGR signaling. The primary ISG rule requires KPNA-mediated nuclear transport and activity of either STAT dimer [8, 40]. The alternative rule requires both dimers instead of either one, while retaining the nuclear-transport requirement. We repeated the fixed-point and asynchronous analyses using this alternative rule. The exact primary rule and node identifiers are given in Tables S3–S4.

Table S9 shows that all 7,000 trajectories reached the clearance-compatible fixed point after dual VP removal under the alternative gate. For VP24 removal alone, all 7,000 trajectories reached fixed-point destinations under the alternative AND-gate formulation. In the primary OR-gate model, 5,898 trajectories reached the iteration limit, and 836 triggered the recurrence diagnostic. The number of confirmed fixed-point destinations therefore depends on the gate definition. The broader contrast between the basal, combined interferon and dual-removal conditions was preserved. The modification changes the logical function without changing the directed dependency graph. The full MaBoSS screening was not repeated under the alternative gate.

**Table S9:** Results with the alternative AND gate in the ISG rule, from 7,000 asynchronous trajectories per condition. All trajectories reached fixed points within the update limit. Two decimal places are shown for the row in which one-decimal rounding would obscure a nonzero count.

| Condition | Distinct fixed points reached | Persistence | Clearance |
| --- | --- | --- | --- |
| Basal | 2 | 6,994 (99.9%) | 6 (0.1%) |
| Type I IFN=1, IFN-$\gamma$=1 | 2 | 6,572 (93.9%) | 428 (6.1%) |
| CTLA4=1, PD1=1 | 1 | 7,000 (100.0%) | 0 (0.0%) |
| CTLA4=1, PD1=0 | 2 | 6,998 (99.97%) | 2 (0.03%) |
| CTLA4=0, PD1=1 | 1 | 7,000 (100.0%) | 0 (0.0%) |
| M1=1, M2=1 | 1 | 7,000 (100.0%) | 0 (0.0%) |
| M1=0, M2=0 | 2 | 6,988 (99.8%) | 12 (0.2%) |
| M1=1, M2=0 | 2 | 6,995 (99.9%) | 5 (0.1%) |
| VP35=0 | 2 | 6,963 (99.5%) | 37 (0.5%) |
| VP35=0, VP24=0 | 1 | 0 (0.0%) | 7,000 (100.0%) |
| VP24=0 | 2 | 6,966 (99.5%) | 34 (0.5%) |

### 11 Supplementary Note S11: Additional model conditions

The structural states for the checkpoint and macrophage conditions are shown in Figure S10. Their asynchronous destination counts and MaBoSS screening-group counts are retained in main-text Table 2. The conditions are included to document the range of logical-model outcomes; they are not predictions of treatment effects.

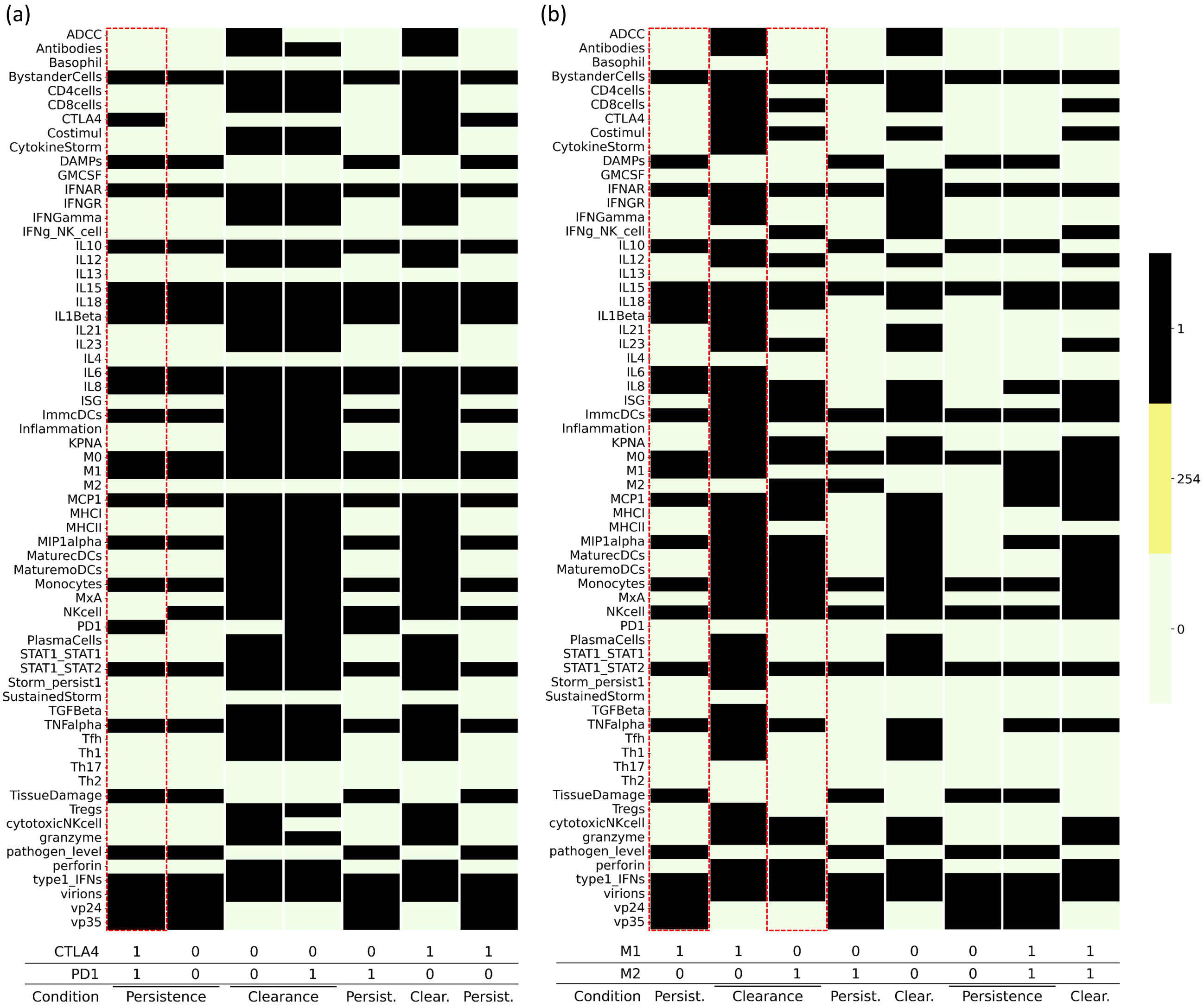


**Figure S10: Structural states under additional model conditions.** (a) Checkpoint combinations. (b) Macrophage combinations. Red dashed outlines highlight biologically interpretable model phenotypes; 254 denotes an unspecified Boolean variable. Destination counts and screening groups are given in main-text Table 2.

### References


[1] Gary Wong, Gary P Kobinger, and Xiangguo Qiu. Characterization of host immune responses in Ebola virus infections. Expert Review of Clinical Immunology, 10(6):781–790, 2014.

[2] Philipp A Ilinykh, Ndongala M Lubaki, Steven G Widen, Lynnsey A Renn, Terence C Theisen, Ronald L Rabin, Thomas G Wood, and Alexander Bukreyev. Different temporal effects of Ebola virus VP35 and VP24 proteins on global gene expression in human dendritic cells. Journal of Virology, 89(15):7567–7583, 2015.

[3] Andrea Rivera and Ilhem Messaoudi. Molecular mechanisms of Ebola pathogenesis. Journal of Leukocyte Biology, 100(5):889–904, 2016.

[4] Laura Falasca, Chiara Agrati, Nicola Petrosillo, Antonino Di Caro, Maria R Capobianchi, Giuseppe Ippolito, and Maria Piacentini. Molecular mechanisms of Ebola virus pathogenesis: focus on cell death. Cell Death & Differentiation, 22(8):1250–1259, 2015.

[5] Christopher F Basler, Xiuyan Wang, Elke Muhlberger, Victor Volchkov, Jason Paragas, Hans-Dieter Klenk, Adolfo Garcia-Sastre, and Peter Palese. The Ebola virus VP35 protein functions as a type I IFN antagonist. Proceedings of the National Academy of Sciences, 97(22):12289–12294, 2000.

[6] Washington B Cardenas, Yueh-Ming Loo, Michael Gale Jr, Amy L Hartman, Christopher R Kimberlin, Luis Martinez-Sobrido, Erica Ollmann Saphire, and Christopher F Basler. Ebola virus VP35 protein binds double-stranded RNA and inhibits alpha/beta interferon production induced by RIG-I signaling. Journal of Virology, 80(11):5168–5178, 2006.

[7] Zengguo Cao, Chenchen Liu, Cheng Peng, Yong Ran, Yulin Yao, Gengfu Xiao, Entao Li, Zixi Chen, Xia Chuai, and Sandra Chiu. Ebola virus VP35 perturbs type I interferon signaling to facilitate viral replication. Virologica Sinica, 38(6):922–930, 2023.

[8] St Patrick Reid, Lawrence W Leung, Amy L Hartman, Osvaldo Martinez, Megan L Shaw, Caroline Carbonnelle, Viktor E Volchkov, Stuart T Nichol, and Christopher F Basler. Ebola virus VP24 binds karyopherin $\alpha$1 and blocks STAT1 nuclear accumulation. Journal of Virology, 80(11):5156–5167, 2006.

[9] St Patrick Reid, Charalampos Valmas, Osvaldo Martinez, Freddy Mauricio Sanchez, and Christopher F Basler. Ebola virus VP24 proteins inhibit the interaction of npi-1 subfamily karyopherin $\alpha$ proteins with activated STAT1. Journal of Virology, 81(24):13469–13477, 2007.

[10] Angela R. Harrison, Shawn Todd, Megan Dearnley, Cassandra T. David, Diane Green, Stephen M. Rawlinson, Gough G. Au, Glenn A. Marsh, and Gregory W. Moseley. Antagonism of STAT3 signalling by Ebola virus. PLOS Pathogens, 17(6):e1009636, 2021.

[11] Hiroaki Kitano, Akira Funahashi, Yukiko Matsuoka, and Kanae Oda. Using process diagrams for the graphical representation of biological networks. Nature Biotechnology, 23(8):961–966, 2005.

[12] Akira Funahashi, Mineo Morohashi, Hiroaki Kitano, and Naoki Tanimura. CellDesigner: a process diagram editor for gene-regulatory and biochemical networks. BioSilico, 1(5):159–162, 2003.

[13] Alan Schmaljohn and George K. Lewis. Cell-targeting antibodies in immunity to Ebola. Pathogens and Disease, 74(4):ftw021, 2016.

[14] Aurelie Ploquin, Yan Zhou, and Nancy J Sullivan. Ebola immunity: gaining a winning position in lightning chess. The Journal of Immunology, 201(3):833–842, 2018.

[15] Delphine C Malherbe, J Brian Kimble, Caroline Atyeo, Stephanie Fischinger, Michelle Meyer, S Gabrielle Cody, Matthew Hyde, Galit Alter, and Alexander Bukreyev. A single-dose intranasal combination panebolavirus vaccine. The Journal of Infectious Diseases, 228(Supplement 7):S648–S659, 2023. doi:10.1093/infdis/jiad266.

[16] Beatriz Escudero-Perez, Philip Lawrence, and Javier Castillo-Olivares. Immune correlates of protection for sars-cov-2, Ebola, and Nipah virus infection. Frontiers in Immunology, 14:1156758, 2023.

[17] Dimitra Zotos, Jonathan M Coquet, Yang Zhang, Amanda Light, Kathy D'Costa, Axel Kallies, Lynn M Corcoran, Dale I Godfrey, Kai-Michael Toellner, Mark J Smyth, et al. IL-21 regulates germinal center B cell differentiation and proliferation through a B cell–intrinsic mechanism. Journal of Experimental Medicine, 207(2):365–378, 2010.

[18] Anita K McElroy, Rama S Akondy, Carl W Davis, Ali H Ellebedy, Aneesh K Mehta, Colleen S Kraft, G Marshall Lyon, Bruce S Ribner, Jay Varkey, John Sidney, et al. Human Ebola virus infection results in substantial immune activation. Proceedings of the National Academy of Sciences, 112(15):4719–4724, 2015.

[19] John A. Hamilton. Gm-csf in inflammation. Journal of Experimental Medicine, 217(1):e20190945, 2020.

[20] Ndongala Michel Lubaki, Patrick Younan, Rodrigo I Santos, Michelle Meyer, Mathieu Iampietro, Richard A Koup, and Alexander Bukreyev. The Ebola interferon-inhibiting domains attenuate and dysregulate cell-mediated immune responses. PLOS Pathogens, 12(12):e1006031, 2016.

[21] Julie M Curtsinger, Debra C Lins, and Matthew F Mescher. Signal 3 determines tolerance versus full activation of naive CD8 T cells: dissociating proliferation from the development of effector function. Journal of Experimental Medicine, 197(9):1141–1151, 2003.

[22] Julie M Curtsinger, Clint S Schmidt, Anna Mondino, Debra C Lins, Ross M Kedl, Marc K Jenkins, and Matthew F Mescher. Inflammatory cytokines provide a third signal for activation of naive CD4+ and CD8+ T cells. The Journal of Immunology, 162(6):3256–3262, 1999.

[23] Mansour Mohamadzadeh, Lieping Chen, and Alan L Schmaljohn. How Ebola and Marburg viruses battle the immune system. Nature Reviews Immunology, 7(7):556–567, 2007.

[24] Theresa L Walunas, Deborah J Lenschow, Christina Y Bakker, Peter S Linsley, Gordon J Freeman, Jonathan M Green, Craig B Thompson, and Jeffrey A Bluestone. CTLA-4 can function as a negative regulator of T cell activation. Immunity, 1(5):405–413, 1994.

[25] Lucy SK Walker and David M Sansom. The emerging role of CTLA4 as a cell-extrinsic regulator of T cell responses. Nature Reviews Immunology, 11(12):852–863, 2011.

[26] Takeshi Takahashi, Tomoyuki Tagami, Sayuri Yamazaki, Toshimitsu Uede, Jun Shimizu, Noriko Sakaguchi, Tak W Mak, and Shimon Sakaguchi. Immunologic self-tolerance maintained by CD25+ CD4+ regulatory T cells constitutively expressing cytotoxic T lymphocyte–associated antigen 4. Journal of Experimental Medicine, 192(2):303–310, 2000.

[27] Paula Ruibal, Lisa Oestereich, Anja Ludtke, Beate Becker-Ziaja, David M. Wozniak, Romy Kerber, Misa Korva, Mar Cabeza-Cabrerizo, Joseph A. Bore, Fara Raymond Koundouno, et al. Unique human immune signature of Ebola virus disease in guinea. Nature, 533(7601):100–104, 2016.

[28] Matthew F Mescher, Julie M Curtsinger, Pujya Agarwal, Kerry A Casey, Michael Gerner, Christopher D Hammerbeck, Flavia Popescu, and Zhengguo Xiao. Signals required for effector and memory CD8+ T cell development. Immunological Reviews, 211(1):81–92, 2006.

[29] Stephanie Reynard, Alexandra Journeaux, Emilie Gloaguen, Justine Schaeffer, Hugo Varet, Natalia Pietrosemoli, Mathieu Mateo, Nicolas Baillet, Cedric Laouenan, Herve Raoul, et al. Immune parameters and outcomes during Ebola virus disease. JCI Insight, 4(1):e125106, 2019.

[30] Nadia Wauquier, Pierre Becquart, Cindy Padilla, Sylvain Baize, and Eric M Leroy. Human fatal Zaire ebola virus infection is associated with an aberrant innate immunity and with massive lymphocyte apoptosis. PLOS Neglected Tropical Diseases, 4(10):e837, 2010.

[31] S Baize, EM Leroy, AJ Georges, MC Georges-Courbot, M Capron, I Bedjabaga, J Lansoud-Soukate, and E Mavoungou. Inflammatory responses in Ebola virus-infected patients. Clinical & Experimental Immunology, 128(1):163–168, 2002.

[32] Aurelie Wiedemann, Emile Foucat, Hakim Hocini, Cecile Lefebvre, Boris P Hejblum, Melany Durand, Miriam Kruger, Alpha Kabinet Keita, Ahidjo Ayouba, Stephane Mely, et al. Long-lasting severe immune dysfunction in Ebola virus disease survivors. Nature Communications, 11(1):3730, 2020.

[33] Anita K. McElroy, Punya Shrivastava-Ranjan, Jessica R. Harmon, Roosecelis B. Martines, Luciana Silva-Flannery, Timothy D. Flietstra, Colleen S. Kraft, Aneesh K. Mehta, G. Marshall Lyon, Jay B. Varkey, et al. Macrophage activation marker soluble CD163 associated with fatal and severe Ebola virus disease in humans. Emerging Infectious Diseases, 25(2):290–298, 2019.

[34] John C Kash, Kathie-Anne Walters, Jason Kindrachuk, David Baxter, Kelsey Scherler, Krisztina B Janosko, Rick D Adams, Andrew S Herbert, Rebekah M James, Spencer W Stonier, et al. Longitudinal peripheral blood transcriptional analysis of a patient with severe Ebola virus disease. Science Translational Medicine, 9(385):eaai9321, 2017.

[35] Florian Ingelfinger, Donatella De Feo, and Burkhard Becher. Gm-csf: Master regulator of the T cell-phagocyte interface during inflammation. Seminars in Immunology, 54:101518, 2021.

[36] Guang-Yu Lian, Qing-Ming Wang, Thomas Shiu-Kwong Mak, Xiao-Ru Huang, Xue-Qing Yu, and Hui-Yao Lan. Disrupting smad3 potentiates the immunostimulatory function of NK cells against lung carcinoma by promoting GM-CSF production. Cellular and Molecular Life Sciences, 81(1):262, 2024.

[37] Volker Schirrmacher. Signaling through RIG-I and type I interferon receptor: Immune activation by Newcastle disease virus in man versus immune evasion by Ebola virus. International Journal of Molecular Medicine, 36(1):3–10, 2015.

[38] Parameshwaran Ramanan, Reed S Shabman, Craig S Brown, Gaya K Amarasinghe, Christopher F Basler, and Daisy W Leung. Filoviral immune evasion mechanisms. Viruses, 3(9):1634–1649, 2011.

[39] Ben X. Wang and Eleanor N. Fish. Global virus outbreaks: Interferons as 1st responders. Seminars in Immunology, 43:101300, 2019.

[40] Annika Kuhl and Stefan Pohlmann. How Ebola virus counters the interferon system. Zoonoses and Public Health, 59:116–131, 2012.

[41] Sahil Jain and Manoj Baranwal. Conserved immunogenic peptides of the Ebola glycoprotein elicit an immune response in human peripheral blood mononuclear cells. Microbiology and Immunology, 65(11):505–511, 2021.

[42] Kai J Rogers and Wendy Maury. The role of mononuclear phagocytes in Ebola virus infection. Journal of Leukocyte Biology, 104(4):717–727, 2018.

[43] Kai J Rogers, Bethany Brunton, Laura Mallinger, Dana Bohan, Kristina M Sevcik, Jing Chen, Natalie Ruggio, and Wendy Maury. Il-4/il-13 polarization of macrophages enhances Ebola virus glycoprotein-dependent infection. PLOS Neglected Tropical Diseases, 13(12):e0007819, 2019.

[44] Francois Villinger, Pierre E Rollin, Sukhdev S Brar, Nathaniel F Chikkala, Jorn Winter, J Bruce Sundstrom, Sherif R Zaki, Robert Swanepoel, Aftab A Ansari, and Clarence J Peters. Markedly elevated levels of interferon (ifn)-$\gamma$, ifn-$\alpha$, interleukin (il)-2, il-10, and tumor necrosis factor-$\alpha$ associated with fatal Ebola virus infection. The Journal of Infectious Diseases, 179(Supplement_1):S188–S191, 1999.

[45] EM Leroy, S Baize, P Debre, J Lansoud-Soukate, and E Mavoungou. Early immune responses accompanying human asymptomatic Ebola infections. Clinical & Experimental Immunology, 124(3):453–460, 2001.

[46] Feiyan Liu, Linda BS Aulin, Sebastiaan SA Kossen, Julius Cathalina, Marlotte Bremmer, Amanda C Foks, Piet H van der Graaf, Matthijs Moerland, and Johan GC van Hasselt. A system pharmacology Boolean network model for the TLR4-mediated inflammatory response in early sepsis. Journal of Pharmacokinetics and Pharmacodynamics, 49(6):645–655, 2022.

[47] Gregory Gautier, Martine Humbert, Florence Deauvieau, Mathieu Scuiller, John Hiscott, Elizabeth EM Bates, Giorgio Trinchieri, Christophe Caux, and Pierre Garrone. A type I interferon autocrine–paracrine loop is involved in toll-like receptor-induced interleukin-12p70 secretion by dendritic cells. Journal of Experimental Medicine, 201(9):1435–1446, 2005.

[48] Ronald L Paquette, Nicholas C Hsu, Sylvia M Kiertscher, Alice N Park, Lawrence Tran, Michael D Roth, and John A Glaspy. Interferon-$\alpha$ and granulocyte-macrophage colony-stimulating factor differentiate peripheral blood monocytes into potent antigen-presenting cells. Journal of Leukocyte Biology, 64(3):358–367, 1998.

[49] Jinfang Zhu. T helper 2 (Th2) cell differentiation, type 2 innate lymphoid cell (ILC2) development and regulation of interleukin-4 (il-4) and il-13 production. Cytokine, 75(1):14–24, 2015.

[50] Katsutoshi Ozaki, Rosanne Spolski, Rachel Ettinger, Hyoung-Pyo Kim, Gang Wang, Chen-Feng Qi, Patrick Hwu, Daniel J Shaffer, Shreeram Akilesh, Derry C Roopenian, et al. Regulation of B cell differentiation and plasma cell generation by IL-21, a novel inducer of Blimp-1 and Bcl-6. The Journal of Immunology, 173(9):5361–5371, 2004.

[51] Emily F Cornish, Iva Filipovic, Fredrika Asenius, David J Williams, and Thomas McDonnell. Innate immune responses to acute viral infection during pregnancy. Frontiers in Immunology, 11:572567, 2020.

[52] Peter Halfmann, Lindsay Hill-Batorski, and Yoshihiro Kawaoka. The induction of IL-1$\beta$ secretion through the nlrp3 inflammasome during Ebola virus infection. The Journal of Infectious Diseases, 218(suppl_5): S504–S507, December 2018.

[53] Shane Crotty. Follicular helper CD4 T cells (Tfh). Annual Review of Immunology, 29(1):621–663, 2011.

[54] Cindy S Ma, Elissa K Deenick, Marcel Batten, and Stuart G Tangye. The origins, function, and regulation of T follicular helper cells. Journal of Experimental Medicine, 209(7):1241–1253, 2012.

[55] Hideki Ebihara, Barry Rockx, Andrea Marzi, Friederike Feldmann, Elaine Haddock, Douglas Brining, Rachel A LaCasse, Don Gardner, and Heinz Feldmann. Host response dynamics following lethal infection of rhesus macaques with Zaire ebolavirus. The Journal of Infectious Diseases, 204(suppl_3): S991– S999, 2011.

[56] Francesca Colavita, Mirella Biava, Concetta Castilletti, Simone Lanini, Rossella Miccio, Gina Portella, Francesco Vairo, Giuseppe Ippolito, Maria Rosaria Capobianchi, Antonino Di Caro, et al. Inflammatory and humoral immune responses during Ebola virus infection in survivor and fatal cases occurred in Sierra Leone during the 2014–2016 outbreak in West Africa. Viruses, 11(4):373, 2019.

[57] Ilhem Messaoudi and Christopher F Basler. Immunological features underlying viral hemorrhagic fevers. Current Opinion in Immunology, 36:38–46, 2015.

[58] Ute Stroher, Elmar West, Harald Bugany, Hans-Dieter Klenk, Hans-Joachim Schnittler, and Heinz Feldmann. Infection and activation of monocytes by Marburg and Ebola viruses. Journal of Virology, 75(22):11025–11033, 2001.

[59] Siddhartha Mahanty, Karen Hutchinson, Sudhanshu Agarwal, Michael McRae, Pierre E Rollin, and Bali Pulendran. Cutting edge: impairment of dendritic cells and adaptive immunity by Ebola and Lassa viruses. The Journal of Immunology, 170(6):2797–2801, 2003.

[60] Ilhem Messaoudi, Gaya K. Amarasinghe, and Christopher F. Basler. Filovirus pathogenesis and immune evasion: insights from Ebola virus and Marburg virus. Nature Reviews Microbiology, 13(11):663–676, 2015.

[61] Anupam Banerjee, Abantika Pal, Debnath Pal, and Pralay Mitra. Ebolavirus interferon antagonists — protein interaction perspectives to combat pathogenesis. Briefings in Functional Genomics, 17(6):392–401, 2018.

[62] Angela L Rasmussen. Host factors in Ebola infection. Annual Review of Genomics and Human Genetics, 17(1):333–351, 2016.

[63] Eleonora Lalle, Mirella Biava, Emanuele Nicastri, Francesca Colavita, Antonino Di Caro, Francesco Vairo, Simone Lanini, Concetta Castilletti, Martin Langer, Alimuddin Zumla, et al. Pulmonary involvement during Ebola virus disease. Viruses, 11(9):780, 2019.

[64] Timothy G. Wanninger, Daniel E. Millian, Omar A. Saldarriaga, Junki Maruyama, Takeshi Saito, Rachel A. Reyna, Satoshi Taniguchi, Esteban Arroyave, Melanie E. Connolly, Heather L. Stevenson, et al. Macrophage infection, activation, and histopathological findings in ebolavirus infection. Frontiers in Cellular and Infection Microbiology, 12:1023557, 2022.

[65] Manisha Gupta, Siddhartha Mahanty, Rafi Ahmed, and Pierre E Rollin. Monocyte-derived human macrophages and peripheral blood mononuclear cells infected with Ebola virus secrete MIP-1$\alpha$ and TNF-$\alpha$ and inhibit poly-IC-induced IFN-$\alpha$ in vitro. Virology, 284(1):20–25, 2001.

[66] Linda Niemetz, Bianca S. Bodmer, Catherine Olal, Beatriz Escudero-Perez, Katharina Hoehn, Andras Bencsik, Molly A. Vickers, Estefania Rodriguez, Lisa Oestereich, Thomas Hoenen, et al. Ebola virus infection of FLT3-dependent, conventional dendritic cells and antigen cross-presentation leads to high levels of T-cell activation. The Journal of Infectious Diseases, 231(2):501–511, 2025.

[67] Benjamin Yen, Lubbertus CF Mulder, Osvaldo Martinez, and Christopher F Basler. Molecular basis for ebolavirus VP35 suppression of human dendritic cell maturation. Journal of Virology, 88(21):12500–12510, 2014.

[68] Christopher F Basler. Innate immune evasion by filoviruses. Virology, 479:122–130, 2015.

[69] Dirk Holzinger, Carl Jorns, Silke Stertz, Stephanie Boisson-Dupuis, Robert Thimme, Manfred Weidmann, Jean-Laurent Casanova, Otto Haller, and Georg Kochs. Induction of mxa gene expression by influenza A virus requires type I or type III interferon signaling. Journal of Virology, 81(14):7776–7785, 2007.

[70] Vincent Deman. Mechanistic insights into vaccine-induced innate immune responses from integrating prior knowledge and experimental data with Boolean models. PhD thesis, Université Paris-Saclay, 2025.

[71] Helen R Wagstaffe, Elizabeth A Clutterbuck, Viki Bockstal, Jeroen N Stoop, Kerstin Luhn, Macaya Douoguih, Georgi Shukarev, Matthew D Snape, Andrew J Pollard, Eleanor M Riley, et al. Ebola virus glycoprotein stimulates IL-18– dependent natural killer cell responses. The Journal of Clinical Investigation, 130(7):3936–3946, 2020.

[72] Stephanie Reynard, Emilie Gloaguen, Nicolas Baillet, Vincent Madelain, Jeremie Guedj, Herve Raoul, Xavier De Lamballerie, Jimmy Mullaert, and Sylvain Baize. Early control of viral load by favipiravir promotes survival to Ebola virus challenge and prevents cytokine storm in non-human primates. PLOS Neglected Tropical Diseases, 15(3):e0009300, 2021.

[73] Murshed H Sarkar, Ryoji Yagi, Yukihiro Endo, Ryo Koyama-Nasu, Yangsong Wang, Ichita Hasegawa, Toshihiro Ito, Ilkka S Junttila, Jinfang Zhu, Motoko Y Kimura, et al. Ifn$\gamma$ suppresses the expression of gfi1 and thereby inhibits Th2 cell proliferation. PLOS ONE, 16(11):e0260204, 2021.

[74] Laurie E Harrington, Robin D Hatton, Paul R Mangan, Henrietta Turner, Theresa L Murphy, Kenneth M Murphy, and Casey T Weaver. Interleukin 17–producing CD4+ effector T cells develop via a lineage distinct from the T helper type 1 and 2 lineages. Nature Immunology, 6(11):1123–1132, 2005.

[75] Lauren W Collison, Creg J Workman, Timothy T Kuo, Kelli Boyd, Yao Wang, Kate M Vignali, Richard Cross, David Sehy, Richard S Blumberg, and Dario AA Vignali. The inhibitory cytokine IL-35 contributes to regulatory T-cell function. Nature, 450(7169):566–569, 2007.

[76] Lauren W Collison, Vandana Chaturvedi, Abigail L Henderson, Paul R Giacomin, Cliff Guy, Jaishree Bankoti, David Finkelstein, Karen Forbes, Creg J Workman, Scott A Brown, et al. IL-35-mediated induction of a potent regulatory T cell population. Nature Immunology, 11(12):1093–1101, 2010.

[77] Wassim Abou-Jaoude, Pedro T Monteiro, Aurelien Naldi, Maximilien Grandclaudon, Vassili Soumelis, Claudine Chaouiya, and Denis Thieffry. Model checking to assess T-helper cell plasticity. Frontiers in Bioengineering and Biotechnology, 2:86, 2015.

[78] Hung Le, Paul Spearman, Stephen N Waggoner, and Karnail Singh. Ebola virus protein vp40 stimulates il-12–and il-18–dependent activation of human natural killer cells. JCI Insight, 7(16):e158902, 2022.

[79] Lawrence W Leung, Osvaldo Martinez, Olivier Reynard, Viktor E Volchkov, and Christopher F Basler. Ebola virus failure to stimulate plasmacytoid dendritic cell interferon responses correlates with impaired cellular entry. The Journal of Infectious Diseases, 204(suppl_3): S973–S977, 2011.

[80] Mathieu Mateo, St Patrick Reid, Lawrence W Leung, Christopher F Basler, and Viktor E Volchkov. Ebolavirus VP24 binding to karyopherins is required for inhibition of interferon signaling. Journal of Virology, 84(2):1169–1175, 2010.

[81] Lawrence W Leung, Man-Seong Park, Osvaldo Martinez, Charalampos Valmas, Carolina B Lopez, and Christopher F Basler. Ebolavirus VP35 suppresses IFN production by conventional, but not plasmacytoid, dendritic cells. Immunology and Cell Biology, 89(7):792–802, 2011.

[82] Courtney Woolsey, Andrea R Menicucci, Robert W Cross, Priya Luthra, Krystle N Agans, Viktoriya Borisevich, Joan B Geisbert, Chad E Mire, Karla A Fenton, Allen Jankeel, et al. A VP35 mutant Ebola virus lacks virulence but can elicit protective immunity to wild-type virus challenge. Cell Reports, 28(12):3032–3046, 2019.
